# RNase κ-dependent piRNA biogenesis connects transposable element regulation to EMT during neural crest to melanocyte progression

**DOI:** 10.64898/2026.12.03.771032

**Authors:** Jeyashri Rengaraju, Keerthic Aswin, Ayesha Nasreen, Babita Sharma, Dharani Alagar Selvam, Ayush Aggarwal, Vinodh Saravanakumar, Sivaprakash Ramalingam, Rajesh Pandey, Sonam Dhamija, Vivek T Natarajan

**Affiliations:** CSIR-Institute of Genomics and Integrative Biology, New Delhi, 110025, India; Academy of Scientific and Innovative Research, Ghaziabad, Uttar Pradesh, 201002, India; Department of Biological Sciences and Bioengineering and Mehta Family Centre for Engineering in Medicine, Indian Institute of Technology Kanpur, Kanpur, UP, 208016, India; Faculty of Life Sciences and Biotechnology, South Asian University, New Delhi, India

**Keywords:** piRNA, Transposable elements, Epithelial to Mesenchymal Transition, Neural crest cells, Melanocyte, scRNA sequencing, CRISPR

## Abstract

Neural crest cells (NCCs) undergo profound changes in cellular identity, epithelial–mesenchymal properties, and migratory behaviour to form differentiated lineages, including melanocytes. RNase κ emerged as a candidate regulator of melanocyte lineage specification, identified from zebrafish single-cell RNA-sequencing. Functional studies in zebrafish and human induced pluripotent stem cell (hiPSC)-derived melanocyte differentiation models revealed that RNase κ deficiency impairs melanocyte development and maturation. RNase κ loss was associated with the persistence of epithelial and pre-migratory neural crest cell states exhibiting hybrid epithelial–mesenchymal (EMT) characteristics, accompanied by impaired neural crest cell migration and reduced progression toward the melanocyte lineage. RNase κ altered the piRNA (Piwi-interacting RNA) repertoire, accompanied by regulation of transposable element (TE) expression and altered expression of EMT-associated genes located in the vicinity of TEs during hiPSC differentiation toward pigment progenitors. Thus our findings reveal an underappreciated role for somatic piRNAs in neural crest cells, linking transposable element regulation to the control of EMT-associated gene expression across vertebrate NCCs.

## Introduction

The generation of distinct differentiated cell types from multipotent Neural crest cells (NCCs) requires coordinated changes in gene expression that progressively establish lineage-specific cellular identities (*1*). NCCs originating in the neural tube upon closure undergo epithelial–mesenchymal transition (EMT) and delaminate from the dorsal neural tube as migratory progenitors that give rise to multiple cell types (*2–4*). Neural crest migration is governed by intrinsic transcriptional programs and extrinsic environmental cues that guide cells to specific embryonic destinations, where local signals influence their subsequent lineage diversification (*2*). The timing and regulation of EMT therefore represent important control points that influence cellular delamination and migration, as well as developmental progression toward specific lineage identities (*5*, *6*). Among neural crest derivatives, melanocyte specification is relatively well characterized (*7–10*). This process involves the progressive acquisition of a lineage-specific transcriptional program by multipotent NCCs (*10*, *11*). The transcription factor MITF, acting downstream of SOX10 and PAX3, plays a central role in melanocyte specification and differentiation, while extracellular signals, including WNT/β-catenin, SCF/KIT, and EDN3, further regulate melanocyte development (*12–18*). The effects of these signals depend on the cellular context, highlighting the importance of intrinsic regulatory states that progressively equip NCCs to adopt specific lineages (*19*, *20*). Nevertheless, melanocyte development involves coordinated yet distinct molecular programs governing lineage specification, migration, and differentiation, suggesting that MITF activation alone may not fully account for the cellular and molecular transitions underlying the acquisition of melanocyte identity (*10*, *21–23*). Many neural crest derivatives, including melanocytes adopt an epithelial like state with the expression of E-Cadherin and P-Cadherin, possibly involving mesenchymal–epithelial transition (MET) to integrate into their target tissues (*24–26*). Thus, NCC progression toward the melanocyte lineage involves coordinated changes in cellular behaviour and lineage-specific gene expression. These processes suggest that additional regulatory mechanisms may contribute to coordinating cellular transitions with the acquisition of melanocyte identity (*27–31*).

Small non-coding RNAs represent one such layer of regulation, with the potential to modulate gene expression during development (*32*, *33*). Among small non-coding RNAs, PIWI-interacting RNAs (piRNAs) are typically 24–34 nucleotides long and exhibit characteristic sequence features, including a preference for uridine at the 5′ end (1U) and adenine at position 10 (10A), reflecting features of piRNA biogenesis and target recognition. Mature piRNAs also possess a characteristic 2′-O-methyl modification at the 3′ terminal nucleotide, which enhances their stability and protects them from degradation by exonucleases (*34*, *35*). piRNAs associate with PIWI-clade Argonaute proteins to mediate sequence-guided silencing of transposable elements (TEs) and, in some contexts, other target genes through transcriptional and post-transcriptional mechanisms (*36–39*). By restricting TE activity, piRNAs contribute to genome stability and the mechanisms are well understood in the germline. Although best characterised in the germline, emerging evidence implicates piRNA-associated pathways in somatic gene regulation, stem cell maintenance, and cancer (*40–44*). A developmental role for piRNA-associated regulation is supported by a study in chick embryos, where perturbation of the piRNA machinery impairs neural crest delamination and migration through regulation of the TE-derived gene Early Response to Neural Induction (ERNI), which modulates SOX2 expression and neural crest progenitor properties (*45*). These findings link piRNA-associated regulation to neural crest EMT, raising the possibility that similar mechanisms may contribute to subsequent lineage progression, including melanocyte specification. However, the molecular regulators that couple RNA-mediated processes to these developmental transitions remain to be identified.

RNase κ is an evolutionarily conserved endoribonuclease with a moonlighting function as a component of V-ATPase complex involved in membrane trafficking, lysosomal homeostasis and endosomal acidification (*46–48*). Recently the endo-ribonuclease function of RNase κ has been implicated in piRNA biogenesis, that further controls TE silencing in *Bombyx mori* germ cells (*49*). More recent studies have associated it with circular RNA turnover during ageing and cellular stress (*50*, *51*). However, its potential role in somatic cells if any, remains unexplored. Here, we show that RNase κ deficiency impairs EMT-associated cellular transitions in neural crest cells, compromising their migratory potential and subsequent melanocyte lineage progression. We further demonstrate that RNase κ contributes to the biogenesis of a subset of piRNAs during neural crest-to-melanocyte differentiation, with its loss associated with altered TE expression, particularly at loci proximal to genes involved in EMT regulation. Together, our findings establish RNase κ as a regulator of neural crest development and melanocyte specification, acting through piRNA biogenesis to maintain TE homeostasis and thereby influence the expression of nearby EMT-associated genes.

## Results

### RNase κ is required for functional melanocyte formation

To identify potential novel regulators of neural crest progression toward the melanocyte lineage, publicly available single-cell RNA-sequencing data from developing zebrafish embryos were reanalysed (*52*) (Supplementary Fig S1A). Analysis of neural crest cells revealed expression of *rnaseκ-a* at both 18 and 24 hpf in the *crestin* positive cells, with increased expression in pigment progenitor populations at 24 hpf (Supplementary Fig S1B). The expression of *rnaseκ-a* across this developmental window, during which neural crest cells progressively acquire lineage-specific identities, suggested a potential role in neural crest progression toward the melanocyte lineage. *rnaseκ-a* was therefore prioritised for further investigation of its role in neural crest progression and melanocyte lineage specification.

To investigate the role of RNase κ during the progression of neural crest cells (NCCs) toward the melanocyte lineage, we established a human iPSC-based melanocyte differentiation model adapted from Mica et al., 2013 (Fig 1A). RNase κ knockout (KO) iPSC lines were generated using a dual-sgRNA–SpCas9 ribonucleoprotein (RNP) approach, and targeted insertion/deletion (indel) mutations were confirmed by Sanger sequencing (Supplementary Fig S1C). Independent single-cell clones carrying the targeted mutations were further validated for loss of RNase κ protein by western blot analysis (Supplementary Fig S1D).

**Figure 1.**
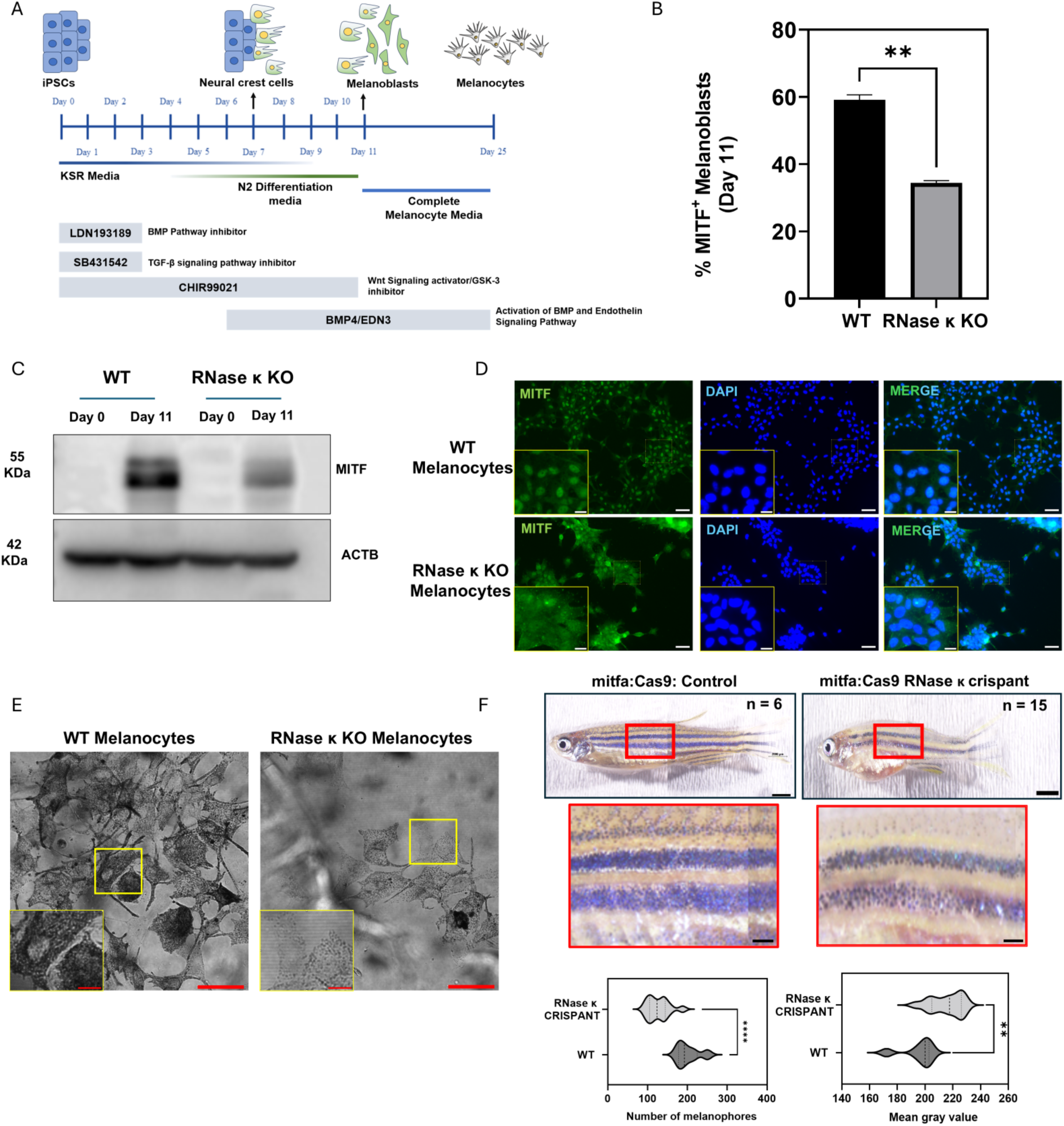
RNase κ is required for melanocyte specification and maturation. (A) Schematic representation of the human iPSC-to-melanocyte differentiation protocol, adapted from Mica et al. (2013), highlighting the major developmental stages. (B) Flow cytometric quantification of MITF-positive cells at Day 11 (melanoblast stage) in WT and RNase κ KO cultures. Data are presented as mean ± SD from two biological replicates. Statistical significance was assessed using an unpaired Student’s *t*-test. ** *p* < 0.01. (C) Western blot analysis of MITF protein expression in WT and RNase κ KO cells at Day 0 (iPSCs) and Day 11 (melanoblasts). β-Actin (ACTB) served as the loading control. Representative data from one biological replicate are shown. (D) Representative immunofluorescence images showing MITF expression in WT- and RNase κ KO-derived melanocytes at Day 21 of differentiation. Nuclei were counterstained with DAPI. Scale bars: 50 μm (main images) and 15 μm (insets). (E) Representative brightfield images showing the morphology and pigmentation of WT- and RNase κ KO-derived melanocytes. Scale bars: 400 μm (main images) and 100 μm (insets). (F) Representative images of 3-month-old zebrafish following melanophore-specific ablation of *rnaseκ-a*, showing melanophore distribution and pigmentation. Red boxes indicate regions of reduced melanophore density, shown at higher magnification in the corresponding insets. Melanophore number and mean gray value were quantified in control (*mitfa*:Cas9; n = 6) and *rnaseκ-a* crispant (*mitfa*:Cas9; n = 14) fish. Mean gray value is inversely correlated with melanin content. Statistical significance was assessed using an unpaired Student’s *t*-test with Welch’s correction. Scale bars: 2 mm (whole-fish images) and 1 mm (insets).

We assessed whether loss of RNase κ affected the pluripotent state of the iPSCs prior to differentiation. Immunofluorescence analysis confirmed the expression of the pluripotency-associated markers OCT4 and SSEA4 in both RNase κ KO and wild-type (WT) iPSCs, although their expression appeared to be modestly reduced in the KO cells (Supplementary Fig S1E). These findings indicate that RNase κ loss does not overtly affect the maintenance of the pluripotent state under the conditions examined, allowing the KO iPSCs to be used to investigate subsequent progression toward the melanocyte lineage.

Wild-type (WT) and RNase κ KO iPSCs were subjected to melanocyte differentiation to assess the requirement for RNase κ in progression toward the melanocyte lineage. Towards this the melanoblast population was evaluated on day 11 by quantifying MITF-positive cells by flow cytometry. The proportion of MITF-positive cells was reduced in the RNase κ KO condition compared with WT, indicating impaired acquisition of melanoblast identity in the absence of RNase κ (Fig 1B). Consistent with this observation, western blot analysis showed reduced MITF protein levels in RNase κ KO melanoblasts (Fig 1C).

Immunofluorescence of MITF following further differentiation toward mature melanocytes was then carried out. Interestingly, MITF was predominantly localized to the nucleus in WT melanocytes, whereas RNase κ KO melanocytes exhibited a more diffuse, predominantly cytoplasmic distribution of MITF (Fig 1D). The altered localization of MITF, together with its reduced abundance, suggests impaired establishment or maintenance of the melanocyte transcriptional program under the control of RNase κ. Consistent with this phenotype, RNase κ KO melanocytes exhibited reduced pigmentation upon further differentiation (Fig 1E).

To assess the role of RNase κ in melanocyte development *in vivo*, we generated melanocyte lineage-specific RNase κ crispants in zebrafish (*Danio rerio)*. This approach enabled us to assess the evolutionary conservation of RNase κ function in melanocyte development and determine whether the phenotype was cell-autonomous *in vivo*. A modified transgenic MiniCoopR construct adapted from Sharma et al., 2025 was used to generate melanocyte-specific *rnaseκ-a* crispants using *mitfa* promoter driven expression of Cas9 (*54*). Consistent with the human iPSC differentiation model, *rnaseκ-a* crispant fishes exhibited a significant reduction in melanophore number and pigmentation compared with the corresponding control condition with a non-targeting sgRNA (Fig 1F). Together, these findings support a conserved role for RNase κ in the progression and maturation of melanocytes, possibly due to alterations in melanoblast specification and impaired pigmentation programs.

### RNase κ is required for transcriptional progression of neural crest cells toward melanoblast identity

While the expression of RNase κ surges in pigment lineage by 18hpf concomitant with that of mitfa, low but detectable levels of the transcript are seen as early as 10hpf and also the 14 hpf *crestin* positive neural crest cells of zebrafish (Supplementary Fig S1A). Therefore it is likely that RNase κ could play a role in neural crest cells before their commitment to the pigment cell lineage. To capture the transcriptional changes associated with the loss of RNase κ during progression toward melanoblast identity, bulk mRNA sequencing was performed at three developmental stages—iPSCs, neural crest cells (NCCs), and melanoblasts—from WT and RNase κ KO conditions (Fig 1A). Principal component analysis (PCA) revealed that developmental stage accounted for the major source of transcriptional variation across the samples, with iPSCs, NCCs, and melanoblasts forming distinct clusters. While WT and RNase κ KO iPSCs clustered closely together, indicating broadly similar global transcriptional profiles at the pluripotent stage, RNase κ KO NCCs and melanoblasts were separated from their respective WT populations suggesting differences in these states to be RNase κ dependent (Fig 2A). Thus, although loss of RNase κ had limited effects on the global transcriptome of iPSCs, transcriptional differences become apparent during progression toward the NCC and melanoblast states.

**Figure 2.**
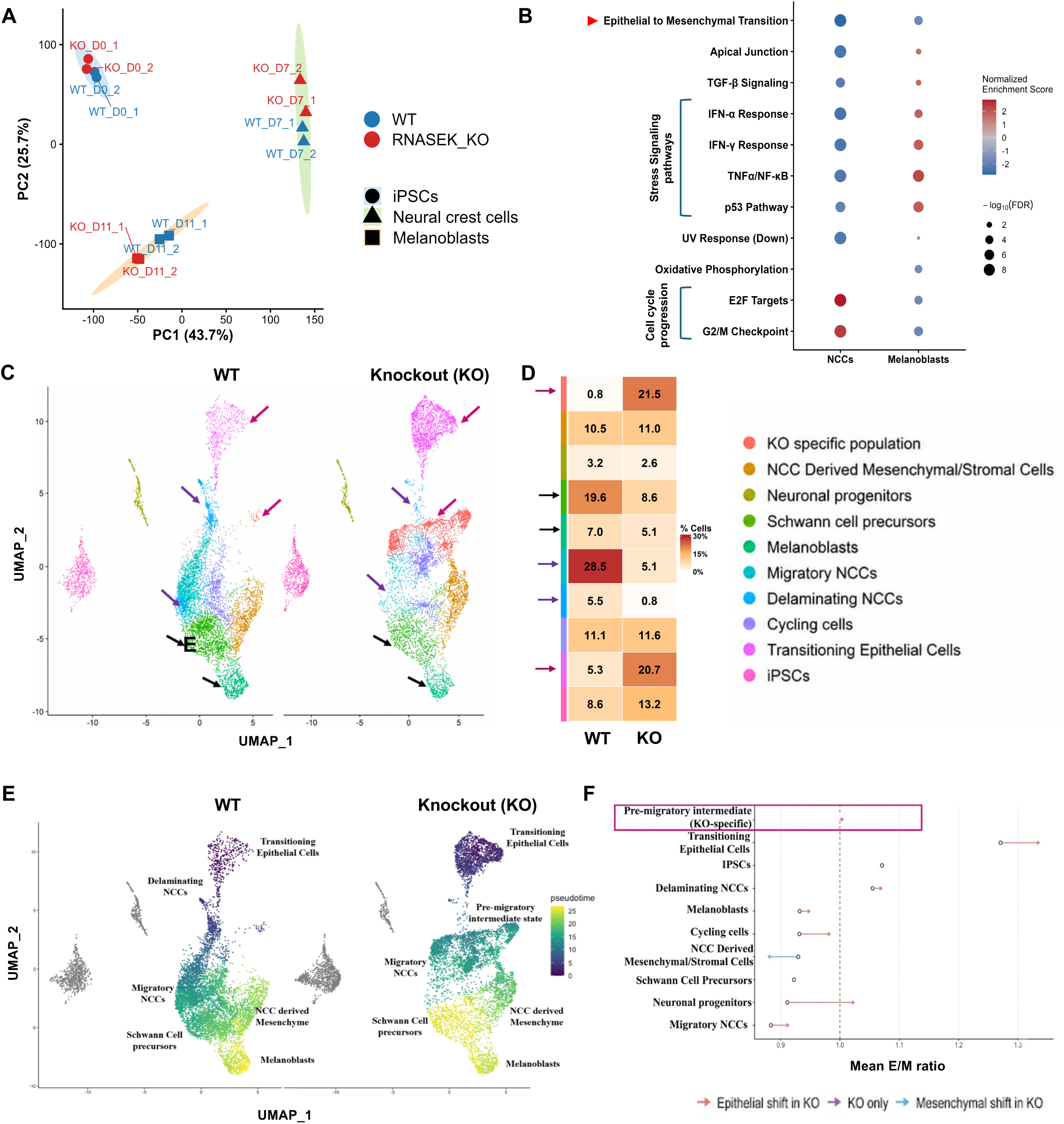
RNase κ promotes neural crest progression and acquisition of migratory competence. (A) Principal component analysis (PCA) of wild-type and RNase κ knockout iPSCs, neural crest cells (NCCs), and melanoblasts based on normalised bulk RNA-sequencing gene expression profiles. (B) Gene set enrichment analysis (GSEA) of Reactome pathways in RNase κ knockout NCCs and melanoblasts relative to their corresponding wild-type stages. Selected pathways showing prominent enrichment or depletion in the knockout condition are depicted, with normalized enrichment scores (NES) indicating the direction and magnitude of enrichment and −log₁₀(FDR) representing the statistical significance of pathway enrichment. (C-D) UMAP representation of the integrated single-cell RNA-sequencing data from wild-type and RNase κ knockout conditions, showing the identified cellular populations and their relative abundance across annotated clusters. Cluster annotations, based on marker gene expression, are indicated on the right. Magenta arrows denote clusters with increased representation in the knockout, whereas violet and black arrows indicate clusters with marked and modest reductions in relative abundance, respectively. (E) UMAP representations coloured according to inferred pseudotime, illustrating the predicted developmental progression of neural crest cells toward the melanoblast state in wild-type and RNase κ knockout conditions. (F) Dumbbell plot showing the epithelial-to-mesenchymal (E/M) ratio across corresponding cell clusters in wild-type and RNase κ knockout conditions. Changes in the E/M ratio reflect differences in epithelial and mesenchymal transcriptional states associated with RNase κ loss. Arrows indicate the direction and magnitude of the shift in E/M ratio from wild type to knockout, with the circle at the arrow base representing the wild-type (WT) value and the arrowhead indicating the corresponding knockout (KO) value for each cell population.

The functional processes associated with these stage-specific transcriptional changes were then studied. During the transition from iPSCs to NCCs, WT cells showed enrichment of molecular functions related to extracellular matrix (ECM) organization and cytoskeletal remodeling, including laminin, collagen, integrin, and platelet-derived growth factor binding, as well as actin and small GTPase binding (Supplementary Fig 2A). These functions are consistent with the structural and cytoskeletal remodeling accompanying acquisition of migratory NCC characteristics (*55–57*). In contrast, these ECM- and cytoskeleton-associated functions were not comparably enriched in RNase κ KO NCCs, suggesting altered acquisition of the transcriptional programs associated with the NCC state (Supplementary Fig S2A). During the transition from NCCs to melanoblasts, WT cells showed enrichment of pigment-cell-associated functions, consistent with the acquisition of melanoblast identity. These processes showed substantially reduced enrichment in RNase κ KO cells compared with WT, indicating further divergence of the KO transcriptional state during melanoblast specification (Supplementary Fig S2B). Together, these findings suggest that loss of RNase κ is associated with stage-specific disruption of transcriptional programs linked to NCC migration and subsequent acquisition of melanoblast characteristics.

To further trace the relevant pathways associated with transcriptional changes, KEGG pathway enrichment analysis was performed for WT and RNase κ KO cells at NCCs and melanoblast stages. The epithelial-to-mesenchymal transition (EMT) pathway was among the most prominently dysregulated pathways in RNase κ KO cells across both these developmental stages (Fig 2B). RNase κ KO melanoblasts additionally showed enrichment of stress-responsive pathways, including type I and type II interferon, TGF-β, TNF-α/NF-κB, and p53 signaling, together with reduced enrichment of cell-cycle-associated pathways. Among the dysregulated pathways, TGF-β signaling, a key regulator of EMT (*58–61*), was altered, consistent with the enrichment of EMT-related processes in both neural crest and melanoblast states. The enrichment of type I and type II interferon signaling likely reflects additional changes in cellular RNA homeostasis (*62*, *63*). Given that RNase κ is an endoribonuclease, its loss may disrupt RNA regulatory mechanisms, thereby altering transcriptomic profiles and potentially triggering interferon signaling in RNase κ knockout cells. Most notably, the reduced enrichment of EMT-associated pathways was consistent with the stage-specific functional analysis, in which RNase κ KO NCCs showed reduced enrichment of ECM- and cytoskeleton-associated programs during the iPSC-to-NCC transition. Thus far, these findings suggest that cellular remodeling and EMT-associated transcriptional programs are perturbed during progression from iPSCs through NCCs toward the melanoblast state in the absence of RNase κ.

### RNase κ channelizes progression through neural crest developmental states

The bulk transcriptomic analysis revealed divergence between WT and RNase κ KO cells during progression towards the melanoblast state. To identify the cellular populations contributing to this divergence and determine when the differences emerge, single-cell RNA sequencing (scRNA-seq) was performed on WT and RNase κ KO cells collected at day 0, day 7, and day 9 of differentiation. The three stages, representing iPSCs, neural crest and cells progressing toward the melanoblast state, were pooled in a ratio of 20 : 40 : 40 (Fig 2C). Integration of the datasets resolved distinct developmental populations, including transitioning epithelial cells, delaminating and migratory NCCs, cycling NCCs, schwann cell precursors, neuronal progenitors, NCC-derived mesenchymal cells, and melanoblasts, based on established lineage annotations adapted from Soldatov et al., 2019 (Supplementary Fig S2C and Supplementary table S3).

Although the major developmental populations were retained following RNase κ loss, their relative abundance was markedly altered (Fig 2C&D). Interestingly, RNase κ KO cells showed an expansion of the transitioning epithelial population and the emergence of a distinct KO-enriched population expressing early neural plate border and pre-migratory neural crest markers, including *MSX1, MSX2, ZIC1,* and *ZIC4* (Fig 2D and Supplementary Fig S2D) (*65*, *66*). In contrast, delaminating NCCs were reduced, with a more pronounced reduction in migratory NCCs, accompanied by a modest reduction in schwann cell precursors and melanoblasts. These changes in population composition suggested a disruption in progression beyond the pre-migratory neural crest state following RNase κ loss.

Consistent with this altered population distribution, pseudotime-analysis revealed distinct developmental trajectories between WT and RNase κ KO cells (Fig 2E and Supplementary table S4). In WT, cells progressed from transitioning epithelial states through delaminating and migratory NCC states before diversifying toward downstream neural crest populations, concluding in melanoblasts. In contrast, the KO trajectory showed accumulation within a pre-migratory intermediate population and reduced representation of subsequent delaminating and migratory states. Moreover, early neural crest markers such as *MSX1* and *MSX2* remained expressed in cells occupying later NCC states in the KO condition, whereas genes associated with progression toward these states were reduced (Supplementary Fig S2D). Together, these findings indicate that RNase κ loss is associated with persistence of an early neural crest transcriptional state and altered progression through subsequent NCC states.

Given the prominent dysregulation of EMT in both the NCC and melanoblast stages, and its central role in neural crest differentiation and cell migration, we next investigated whether RNase κ loss alters the epithelial–mesenchymal transcriptional states associated with these transitions. Epithelial to Mesenchymal gene expression ratio (E/M module) scoring (Refer Material and Methods) (*67–69*) revealed predominance of epithelial programs in early epithelial and NCC states and increasing mesenchymal representation in later NCC-derived populations, including melanoblasts (Supplementary Fig S2E). Notably, the KO-enriched pre-migratory population exhibited a balanced epithelial–mesenchymal state, consistent with acquisition of mesenchymal features without complete resolution of the epithelial program. Comparison of corresponding WT and KO populations further revealed a relative shift toward epithelial gene expression across several NCC-derived populations, including populations that had otherwise acquired mesenchymal and lineage-associated features (Fig 2F). Thus, RNase κ loss is associated with persistence of epithelial transcriptional state during neural crest progression, suggesting incomplete resolution of the EMT.

### Neural crest-specific loss of RNase κ recapitulates altered developmental states in zebrafish

Since rnaseκ-a is expressed before mitfa in crestin-positive cells, we generated neural crest-specific rnaseκ-a crispants using a crestin promoter-driven Cas9-GFP construct. This allowed us to determine whether the developmental defects caused by RNase κ loss were also observed in zebrafish (Supplementary Fig S3A). Neural crest-specific expression of the transgene was confirmed by enrichment of candidate marker genes in GFP-positive sorted cells (Supplementary Fig S3B). Enriched cells were isolated at ∼20 hpf from control and *rnaseκ-a* crispant embryos and subjected to single-cell RNA sequencing (Fig 3A).

**Figure 3.**
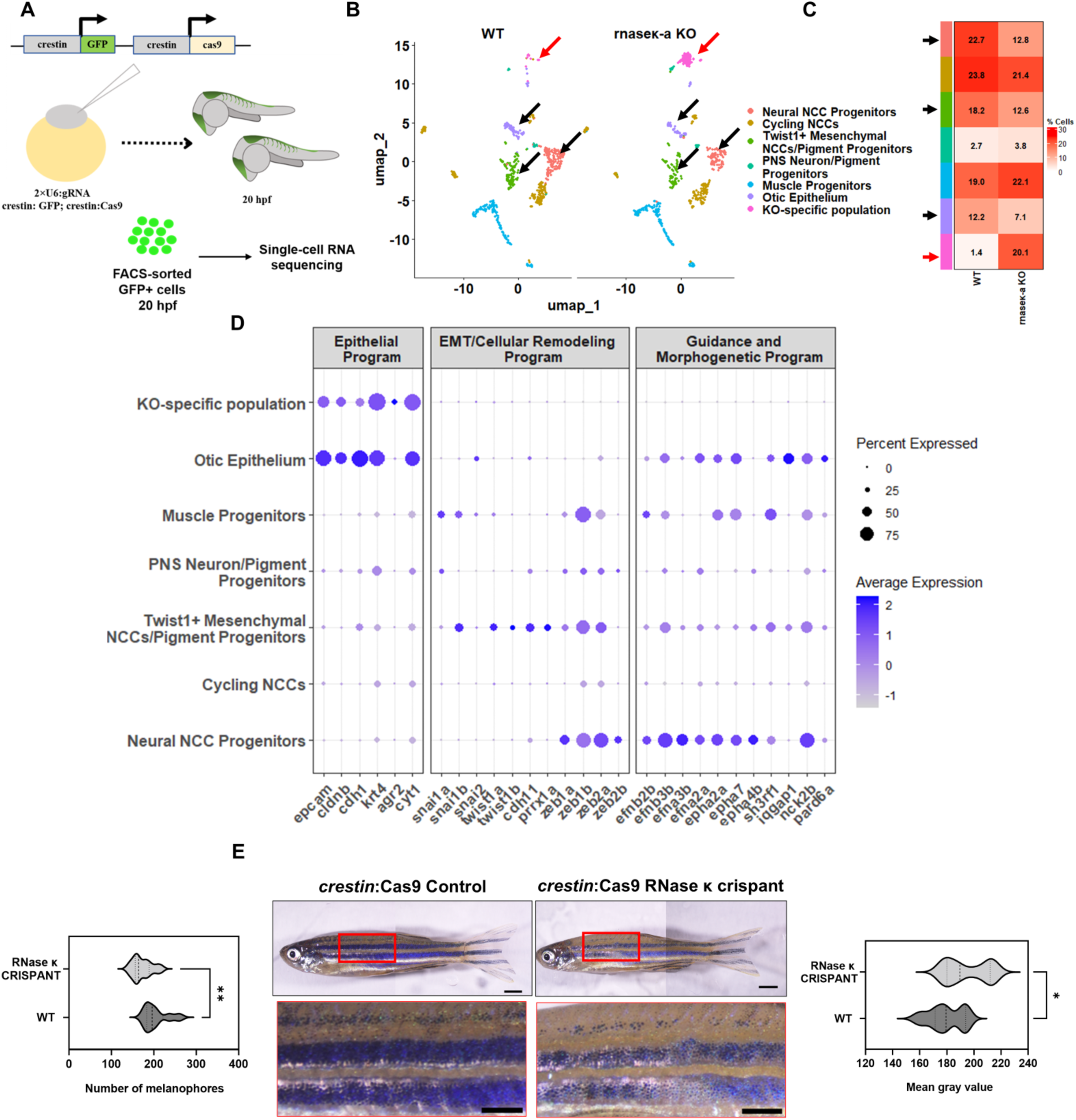
Neural crest-specific loss of RNase κ recapitulates altered developmental states in zebrafish. (A) Schematic representation of the neural crest-specific CRISPR–Cas9-mediated *rnaseκ-a* ablation strategy in zebrafish and the experimental workflow for isolation of neural crest cells and subsequent single-cell RNA sequencing. (B) UMAP representation of the integrated single-cell RNA-sequencing dataset, shown separately for wild-type (WT) and *rnaseκ-a*-ablated conditions, with the identified neural crest and neural crest-derived cell populations annotated. (C) Relative abundance of cells within each identified population in WT and *rnaseκ-a*-ablated conditions. The red arrow indicates the population showing increased representation following *rnaseκ-a* ablation, whereas black arrows indicate populations showing reduced representation in the ablated condition. (D) Dot plot showing the expression of genes representing three functional transcriptional modules—epithelial identity, EMT/cellular remodelling, and guidance/morphogenesis— across the identified neural crest populations. (E) Representative images of 3-month-old zebrafish showing melanophore distribution and pigmentation following neural crest-specific ablation of *rnaseκ-a*. Quantification of melanophore number (left) and Mean gray value (right) is shown alongside the representative images. Red boxes indicate regions of reduced melanophore density, which are shown at higher magnification in the corresponding insets. Mean gray value is inversely correlated with melanin content. Scale bars: 2 mm for whole-fish images and 1 mm for insets.

Integration of the datasets resolved major developmental populations, including otic epithelium, neural crest progenitors, cycling NCCs, Twist1^+^ NCC-derived mesenchymal progenitors, peripheral neuronal/pigment progenitors, and muscle progenitors which were annotated based on (*70*, *71*) (Supplementary table S5). Comparison of the control and *rnaseκ-a* crispant populations revealed the emergence of a distinct KO-enriched population accompanied by a modest reduction in several other developmental populations. The KO-enriched population exhibited a prominent epithelial transcriptional profile, recapitulating the epithelial-like population observed following RNase κ loss in the human iPSC differentiation model (Supplementary Fig S3C). Gene set enrichment analysis revealed increased representation of translation, RNA processing, ER–Golgi trafficking, and vesicle-associated programs, indicating that the epithelial-like population exhibits a distinct transcriptional profile involving RNA metabolism and protein processing. Similar alterations in translational and secretory-pathway programs have been reported in studies examining EMT-associated cell states (*72–74*). In contrast, Eph/ephrin-associated signaling and cell guidance programs were reduced. Eph/ephrin signaling has established roles in neural crest cell positioning and migration, including regulation of repulsive and adhesive responses during neural crest pathfinding (*75*, *76*). Consistent with these pathway-level changes, the KO-enriched population showed prominent epithelial gene expression but reduced representation of EMT/cellular-remodeling and guidance/morphogenetic programs compared with the other developmental populations (Fig 4D).

**Figure 4.**
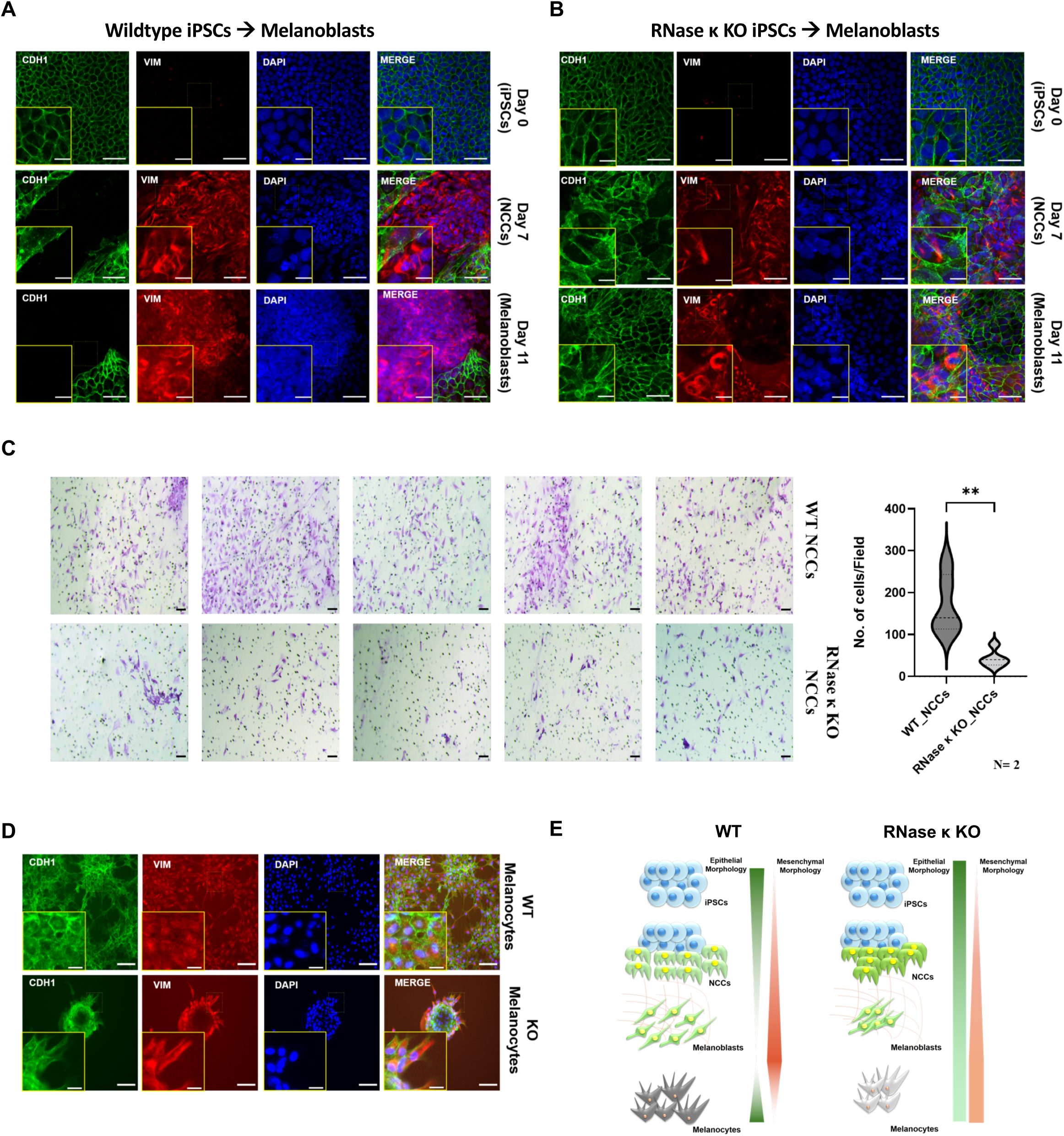
RNase κ regulates epithelial-to-mesenchymal transition during melanocyte lineage progression. (A–B) Representative immunofluorescence images showing CDH1 and VIM expression during the transition from iPSCs to melanoblasts under wild-type (WT) and RNase κ knockout (KO) conditions, illustrating changes in epithelial and mesenchymal marker expression. Nuclei were counterstained with DAPI. Scale bars: 50 μm (main images) and 15 μm (insets). (C–D) Representative crystal violet-stained images of migrated neural crest cells (NCCs) in the Transwell migration assay under WT and RNase κ KO conditions, with corresponding violin plots showing the number of migrated cells per field. Each data point represents the cell count from one of five fields analysed in a single biological replicate. Statistical significance was assessed using an unpaired Student’s *t*-test. The experiment was repeated twice to assess consistency across biological replicates. Scale bar: 20 μm. (E) Representative immunofluorescence images showing CDH1 and VIM expression in differentiated melanocytes derived from the corresponding WT and RNase κ KO melanoblast populations. Nuclei were counterstained with DAPI. Scale bars: 50 μm (main images) and 15 μm (insets). (F) Schematic summary of the differences in EMT dynamics during iPSC-to-melanocyte differentiation under WT and RNase κ KO conditions.

Finally, assessment of adult melanophore development revealed a significant reduction in melanophore number and pigmentation in *rnaseκ-a* crispants compared with controls (Fig 4E). Thus, neural crest-specific loss of RNase κ in zebrafish recapitulates the altered epithelial/mesenchymal transcriptional state observed in the human differentiation model and is accompanied by impaired melanophore development. To delineate the molecular mechanisms underlying these defects, we returned to the iPSC-based model, which allows us to study cells at defined developmental states.

### RNase κ promotes resolution of epithelial and mesenchymal states during neural crest differentiation

The retention of epithelial transcriptional signature emerged as a consistent feature of RNase κ loss across both the human and zebrafish transcriptomic datasets. Further defining this phenotype, GSE analysis of EMT-associated gene set revealed negative enrichment score in RNase κ KO cells relative to WT in both NCC and melanoblasts (Supplementary Fig S4A-B). Widespread reduction in the expression of EMT-associated genes observed in the KO condition is consistent with the altered epithelial–mesenchymal state identified by single-cell analysis. The scRNA-seq analysis indicated that RNase κ KO cells accumulated in transitional epithelial and pre-migratory states, exhibited increased epithelial module scores across several developmental populations. qPCR analysis demonstrated persistent CDH1 expression in RNase κ KO cells, whereas its expression decreased during differentiation in WT cells (Supplementary Fig S4C). This was accompanied by a significant increase in the proportion of CDH1-positive NCCs and melanoblasts (Supplementary Fig S4D). On the contrary, VIM expression was markedly reduced in the KO cells, accompanied by a significant reduction in proportion in the melanoblast population (Supplementary Fig S4E-F). To validate these observations at the cellular level, the expression and localization of CDH1 and VIM were assessed by immunofluorescence across the iPSC-to-melanoblast transition. In WT cells, CDH1 expression decreased during differentiation, concomitant with the acquisition of VIM expression from the NCC stage and its subsequent resolution during progression toward melanoblasts (Fig 4A). In contrast, RNase κ KO cells retained CDH1 expression during later stages, including melanoblasts, where CDH1 was co-expressed with VIM (Fig 4B). This persistence of epithelial features alongside mesenchymal marker expression is consistent with a partial or hybrid EMT state (*68*, *69*, *72*, *77–79*). Together, these findings indicate that RNase κ loss alters the resolution of epithelial and mesenchymal transcriptional states during neural crest progression.

This hybrid EMT state was examined for NCC migration. Transwell migration assays revealed a significant reduction in the number of RNase κ KO NCCs migrating through the membrane compared with WT cells, demonstrating reduced migratory capacity in the absence of RNase κ (Fig 4C). Following differentiation towards melanocytes, WT cells acquired a more dispersed morphology, forming distinct, independent cells. In contrast, RNase κ KO cells retained CDH1 expression alongside VIM and remained in compact clusters rather than forming individual cells, as shown in (Fig 4D). Although co-expression of CDH1 and VIM was also detectable in WT melanocytes, both markers were more prominently expressed in the KO condition. These findings indicate persistence of a mixed epithelial–mesenchymal state in RNase κ-deficient melanocytes (Fig 4E). As an endoribonuclease, RNase κ could coordinate these cellular functions by modulating the repertoire of regulatory RNAs during neural crest differentiation. To investigate the molecular mechanisms underlying the observed alterations in EMT, we therefore employed integration of mRNA and small RNA sequencing-based approaches.

### RNase κ regulates piRNA formation during melanocyte lineage progression

RNase κ has been implicated in the biogenesis of piRNA precursors in the germline cells of silk moth, *Bombyx mori* (*49*). In the context of neural crest cells, evidence supporting a developmental role for the piRNA pathway has emerged from studies in chick embryos, where perturbation of piRNA pathway components impairs neural crest cell delamination and migration (*45*). Together, these two observations raise the possibility of RNase κ regulating EMT of neural crest cells through its possible role in piRNA biogenesis.

To assess the involvement of this pathway in melanocyte development, we examined the expression of key components of the piRNA biogenesis and effector machinery across iPSCs, neural crest cells (NCCs), and melanoblasts using RNA-seq data from WT differentiation. These included PIWI proteins (PIWIL1, PIWIL2, PIWIL3, and PIWIL4), Tudor-domain-containing proteins (TDRD1, TDRD5, and TDRD9), and other components associated with piRNA biogenesis and maturation, including MOV10L1, MAEL, PLD6, and HENMT1. Most PIWI family members, particularly PIWIL1, PIWIL2 and PIWIL3 exhibited relatively higher expression in iPSCs (Fig 5A). In contrast, PIWIL4 showed prominent expression at the NCC stage. The expression of these components across the three developmental stages suggests that the piRNA machinery exhibits stage-dependent expression dynamics during the transition from iPSCs to melanoblasts, potentially reflecting distinct roles for individual components during neural crest lineage progression and subsequent melanocyte differentiation.

**Figure 5.**
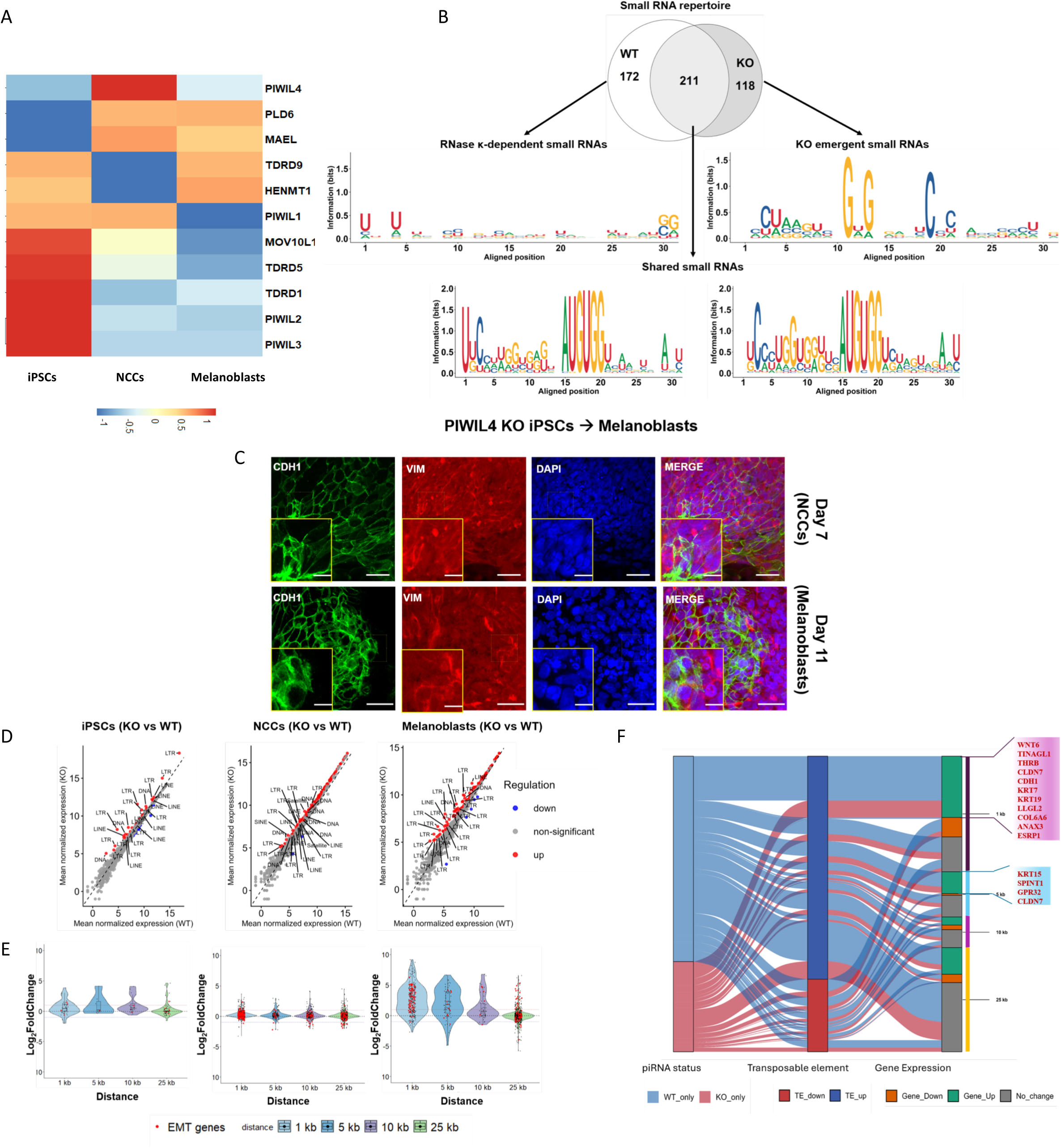
RNase κ regulates transposable element homeostasis during melanocyte development via piRNAs. (A) Heatmap showing the z-score-normalised relative expression of piRNA biogenesis and effector proteins during differentiation of wild-type (WT) iPSCs into melanocytes. (B) Euler diagram illustrating the overlap between the small RNA repertoires in WT and RNase κ knockout (KO) cells, distinguishing RNase κ-dependent small RNAs from KO-emergent small RNAs, with corresponding sequence logos depicting their sequence characteristics. The numbers represent consensus sequences from the small RNA sequencing of two independent biological replicates. (C) Representative immunofluorescence images showing CDH1 and VIM expression in PIWIL4 KO neural crest cells (NCCs) (Day 7) and melanoblasts (Day 11), assessing changes in epithelial and mesenchymal marker expression. The corresponding WT expression profile can be referred from Fig 4A. (D) Scatter plots comparing the mean normalised expression of transposable element (TE) subfamilies between WT and RNase κ KO iPSCs, NCCs, and melanoblasts. Red and blue dots indicate significantly upregulated and downregulated TE subfamilies, respectively, while grey dots indicate non-significant changes. Differential expression was defined by log₂ fold change (KO versus WT) greater than 0 and *p* < 0.05 for upregulated TEs, with the corresponding negative fold change criterion for downregulated TEs. (E) Violin plots showing the log₂ fold change (KO vs WT) in the expression of genes located within 1, 5, 10, and 25 kb of upregulated TE loci. Red dots highlight genes annotated in the EMTome database. (F) Connectivity plot illustrating the associations between RNase κ-dependent (WT-only) and KO-emergent piRNAs (KO-only), dysregulated TE loci, and nearby genes, alongside the expression patterns of the associated genes. Highlighted are the EMT genes which are differentially expressed in the KO contributing the impaired EMT phenotype.

To investigate whether RNase κ influences the small RNA repertoire during melanocyte lineage progression, we enriched for small RNAs from iPSCs, NCCs, and melanoblasts, followed by sodium periodate oxidation to enrich for small RNAs bearing oxidation-resistant 3′ termini, a characteristic of mature piRNAs. Analysis of read-length distributions in wild-type (WT) and RNase κ knockout (KO) samples, pooled across developmental stages, revealed a prominent peak at 24 nucleotides in both genotypes (Supplementary Fig S5A). An integrative analysis of mouse gametes and zygotes identified a 20–22-nt repeat-associated small RNA population alongside a longer population of 27–32-nt RNAs, illustrating the length heterogeneity of small RNAs associated with the piRNA pathway in the germline (*80*). Although these canonical piRNAs are typically longer, the detection of shorter small RNAs is not unprecedented in studies of piRNAs (*39*, *81*). While germline piRNAs are well characterized across species, their somatic roles are only beginning to emerge. Somatic piRNAs may also differ from their germline counterparts in sequence features, including length (*81*).

To examine repertoire diversity and its developmental dynamics, small RNA repertoires were compared independently between WT and RNase κ KO cells at each developmental stage. This analysis revealed genotype-dependent differences in diversity. In the KO, abundance was already reduced at the iPSC stage, followed by substantial changes in the composition during the transition to NCCs and melanoblasts (Supplementary Fig S5B). These findings indicate that RNase κ loss is associated not only with an altered baseline of these small RNAs but also with changes in its dynamics during differentiation. We next distinguished WT-specific sequences, designated *RNase κ-dependent small RNAs*, from KO-specific sequences, designated *KO-emergent small RNAs*, and examined their sequence characteristics and represented as sequence logos. The KO-emergent repertoire displayed markedly different sequence patterns, consistent with the emergence or relative enrichment of small RNAs with divergent sequence characteristics (Fig 5B). Furthermore, the shared repertoire showed a reduction or loss of the prominent 5′ uridine (1U) observed in corresponding WT sequences. Together, these findings indicate that RNase κ loss alters the diversity, developmental composition, and sequence signatures of the oxidation-enriched small RNA population, consistent with a role of RNase κ in shaping a presumptive piRNA repertoire during melanocyte lineage progression.

Studies also implicate RNase κ in circular RNA degradation, suggesting that its loss may affect not only piRNA biogenesis but also the abundance of circRNA. To investigate whether RNase κ contributes to melanocyte development through piRNA-associated regulation, we targeted core components of the piRNA machinery in iPSCs and assessed their effects on melanocyte differentiation. PIWIL4 was selected based on its increased expression in NCCs in the RNA-seq data and its established role as an effector sof piRNA functions (Fig 5A). Beyond its canonical role in genome protection, the PIWIL4–piRNA axis has been implicated in regulating proliferation, apoptosis and epigenetic programmes that sustain cancer stem cell states across diverse tumour contexts (*82–86*). These findings suggest that this axis may influence cellular state transitions, although its contribution to developmental processes remains poorly understood. Immunofluorescence analysis of CDH1 and VIM on days 7 and 11 revealed persistent CDH1 expression in PIWIL4 KO cells, resembling the impaired EMT resolution observed following RNase κ loss (Fig 5C). Consistent with this phenotype, PIWIL4 KO NCCs exhibited reduced migratory capacity in the Transwell migration assay (Supplementary Fig S5C). Together, these findings confirm that piRNA-associated regulation contributes to EMT as has been reported earlier with a further role in neural crest migration during melanocyte lineage progression (*45*).

### RNase κ controls EMT regulation via transposable element homeostasis during melanocyte lineage progression

Given that RNase κ loss alters the oxidation-enriched small RNA repertoire and PIWIL4 knockout recapitulates aspects of the EMT defects observed in RNase κ KO cells, we examined how these altered piRNAs contribute to the transcriptomic changes resulting in EMT defects associated with this phenotype. We did not identify piRNAs directly mapping to EMT-associated genes or other mRNA changes observed in the transcriptome. We therefore investigated an alternative mechanism involving transposable elements (TEs), a well-established mode of piRNA-mediated gene regulation in the germline (*40*, *87*). TE subfamily expression was quantified from RNA-seq data using the TEtranscripts pipeline across WT and RNase κ KO iPSCs, NCCs, and melanoblasts (*88*). Scatter plot comparisons revealed increased expression of multiple TE subfamilies in KO cells relative to WT cells. This increase was progressively observed from iPSCs to melanoblasts, suggesting stage-dependent alterations in TE expression following RNase κ loss.

We asked whether transposable elements regulate gene expression and contribute to EMT and developmental cell migration. Based on the literature, studies reporting the involvement of TEs in EMT across zebrafish, chick, mouse, and human cell systems were selected for further analysis (Supplementary Fig S5D) (*45*, *89*, *90*). TE families and TE-associated regulatory programs altered during development or following TGF-β-induced EMT were examined based on these studies. For human and mouse systems, the dot plot indicates statistically significant enrichment of the reported TE families proximal to EMT-associated genes (<5 kb). In chick and zebrafish systems, the indicated TEs have been functionally implicated in EMT-related processes during development (Supplementary Fig S5E). We assessed whether similar TE families are altered upon RNase κ loss. TE families upregulated in RNase κ KO cells showed substantial overlap with those reported to become accessible and enriched near EMT genes following TGF-β treatment in human MCF10A cells (Supplementary Fig S5E). This overlap reinforces the role of TE families in EMT regulation during human neural crest lineage progression.

To investigate whether altered TE expression is associated with changes in the expression of nearby genes, we used the TELocal pipeline to identify differentially expressed TE loci across the developmental populations and examined the expression of genes within 1, 5, 10, and 25 kb of these loci (*91*). Bulk RNA-seq analysis revealed no appreciable changes in the expression of genes proximal to dysregulated TE loci in iPSCs or NCCs; however, genes within 1- and 5-kb windows of these loci showed substantial upregulation in RNase κ KO melanoblasts (Fig 5E).

To explore whether RNase κ-dependent small RNAs might be associated with the dysregulated TE loci and their neighbouring genes, we integrated the small RNA data with TE subfamilies differentially expressed in RNase κ KO melanoblasts and the expression profiles of genes located at varying distances from these loci. The resulting connectivity analysis linked RNase κ-dependent small RNAs, detected exclusively in WT as well as KO-emergent small RNAs to TE subfamilies dysregulated in KO melanoblasts, including those located near differentially expressed genes. Notably, several genes associated with the persistent epithelial-like state of RNase κ KO melanoblasts, including CDH1, CLDN7, KRT7, KRT15, KRT19, ESRP1, and THRB, were located within 1 or 5 kb of upregulated TE loci (Fig 5F).

Together, these findings reveal an association between RNase κ-dependent small RNAs, TE dysregulation, and altered expression of nearby EMT genes during melanocyte lineage specification. The proximity of upregulated TE loci to genes associated with epithelial identity raises the possibility that altered TE-associated regulatory activity contributes to the persistence of epithelial gene expression and impaired EMT resolution following RNase κ loss. Further functional studies will be required to establish how these TEs regulate the expression of neighbouring genes.

## Discussion

The specification of melanocytes from multipotent neural crest cells involves a series of coordinated cellular transitions that progressively establish lineage identity (*10*, *14*, *21*, *22*, *92*). Beyond the activation of melanocyte-associated transcriptional programs, this progression requires changes in cellular state that accompany neural crest specification, delamination and migration (*11*, *93*). Our findings identify RNase κ as a potential regulator of these transitions, linking its stage-associated expression during neural crest development to the maintenance of appropriate epithelial–mesenchymal states and the progression towards melanocyte identity. Transcriptomic analysis provided the initial evidence of dysregulated EMT in RNase κ KO cells. Single-cell analysis further revealed an altered hybrid epithelial–mesenchymal (E/M) state in premigratory neural crest-like cells, consistent with observations in zebrafish NCCs. Analysis of piRNA profiles established that, like the silk moth, RNase κ contributes to piRNA biogenesis in human cells (*49*). However, the persistence of piRNAs in RNase κ KO cells indicates that this process is not entirely RNase κ-dependent, suggesting alternative pathways of small-RNA biogenesis in human somatic cells. Notably, piRNAs shared between WT and KO cells showed a prominent loss of two 5′-terminal uracil residues in KO cells, providing a clue to the potential RNase κ-dependent cleavage site. It is important to note that the small RNAs identified in the neural crest lineage in this study, although resistant to oxidation, differ in sequence from canonical piRNAs, which have been predominantly characterized in germline cells. The recapitulation of the hybrid EMT phenotype in PIWIL4 KO cells supports a role for piRNA-associated mechanisms in this process. However, further validation is required to establish the identity of these small RNAs as novel piRNAs. In contrast, piRNAs uniquely detected in the knockout may represent a cellular response to TE dysregulation, potentially arising through a biogenesis pathway independent of RNase κ.

The transition from pluripotency through neural crest specification to melanoblast commitment involves extensive changes in cellular identity, accompanied by dynamic changes in TE expression. Notably, *crestin* in zebrafish and *erni* in chick are both derived from transposable elements (TEs), while hominoid-specific TEs have been implicated in shaping neural crest migration during craniofacial development (*94*, *95*). Although these observations do not establish direct regulation of neighbouring genes by TEs, they provide a framework for considering how altered piRNA and TE landscapes may intersect with the gene-expression programmes accompanying neural crest progression towards melanocyte identity.

Although transcriptional alterations were evident as early as the NCC stage, the association between TE dysregulation and EMT-related gene expression emerged only at the melanoblast stage. The cluster-wise E/M ratios for most transitioning populations was greater than 1, indicating epithelization of these cell states. The increased proportion of premigratory NCCs, which retain a balanced epithelial gene expression profile, together with a concomitant reduction in migratory NCCs exhibiting a more mesenchymal phenotype, contributes to population heterogeneity in RNase κ KO cells, potentially masking EMT-associated transcriptional changes in bulk RNA sequencing.

Transposable elements (TEs) are increasingly recognised as components of gene-regulatory landscapes, with implications for genome regulation and cellular identity (*96–99*). Their involvement in EMT-associated regulatory programmes across human, mouse, chick and zebrafish systems suggests that TE regulation may intersect with the cellular-state transitions underlying development and migration. In this context piRNA emerge as regulators of TE during neural crest progression. Our findings highlight RNA-mediated regulation as a potential contributor to the coordination of developmental cell-state transitions alongside established transcriptional programmes during neural crest development towards melanocytes.

## Materials and Methods

### Human induced pluripotent stem cell (hiPSC) culture and generation of RNase κ KO and PIWIL4 KO iPSCs

Human induced pluripotent stem cells (hiPSCs; DYR0100, ATCC ACS-1011; kindly provided by Dr. Sivaprakash Ramalingam) were cultured in StemFlex™ medium (Gibco; Cat. No. A3349401) on Matrigel®-coated culture vessels (Corning; Cat. No. 354277) at 37°C in a humidified atmosphere containing 5% CO₂. Cells were passaged at 70–80% confluency, with Y-27632 supplementation during passaging to enhance cell survival.

RNase κ knockout (KO) and PIWIL4 KO hiPSC lines were generated using CRISPR-Cas9 ribonucleoprotein (RNP)-mediated genome editing. Two chemically modified sgRNAs targeting exonic regions of *RNase κ* and *PIWIL4* (Supplementary Table S6), incorporating terminal 2′-O-methyl modifications, were resuspended in nuclease-free water and stored as 10 μM aliquots. Genome editing was performed as described by Bhargava et al (*100*), with modifications. Briefly, the two sgRNAs were complexed with 5 μg recombinant SpCas9 protein and incubated at room temperature for 10 min. Approximately 2 × 10⁶ hiPSCs were resuspended in Buffer R (Neon® Transfection System 100 μL Kit; Thermo Fisher Scientific; Cat. No. MPK10025), mixed with the RNP complexes, and electroporated at 1,300 V for 30 ms using one pulse. Following electroporation, cells were transferred to Matrigel®-coated six-well plates containing pre-warmed StemFlex™ medium supplemented with Y-27632. After 3 h, the medium was replaced, and cells were allowed to recover for 48–72 h. Single cells were then isolated by fluorescence-activated cell sorting (BD FACSAria II) into 96-well plates to establish clonal knockout lines.

### Directed differentiation of hiPSCs into neural crest cells and melanocytes

Human iPSCs were differentiated into melanocytes following a modified protocol described by (*53*) (Fig 2A). Briefly, cells were cultured initially in KSR medium, followed by gradual transition to N2 medium and subsequently to complete melanocyte medium. Neural induction was initiated using LDN193189 (100 nM) and SB431542 (10 μM) from day 0, followed by activation of canonical WNT signalling using CHIR99021 (3 μM) from day 2. Melanocyte specification was promoted by supplementation with BMP4 (25 ng/mL) and EDN3 (100 nM) from day 6 onwards. Cells were maintained in complete melanocyte medium from day 11 until maturation.

### Bulk RNA-sequencing

Total RNA was isolated from wild-type (WT) and RNase κ knockout (KO) cells collected at Day 0 (hiPSCs), Day 7 (neural crest cells, NCCs), and Day 11 (melanoblasts) using the NucleoSpin TriPrep Kit (Macherey-Nagel) according to the manufacturer’s instructions. RNA integrity was assessed using the Agilent RNA ScreenTape system. Poly(A)-enriched, stranded mRNA-seq libraries were prepared using the Illumina Stranded mRNA Library Preparation Kit, assessed using the Agilent High Sensitivity D1000 ScreenTape assay, and sequenced on an Illumina NextSeq platform to generate 150-bp paired-end reads.

### Zebrafish maintenance and embryo collection

Wild-type *Danio rerio* (Assamese Wild Type, ASWT) were housed under standard laboratory conditions at 28.5°C with a 14 h light/10 h dark photoperiod. Embryos were obtained by natural pairwise mating. All zebrafish experiments were performed in accordance with the institutional guidelines for the care and use of laboratory animals. Embryos were used for morpholino-mediated knockdown and CRISPR-Cas9-based genome editing experiments as described below.

### Generation of melanocyte-specific and neural crest-specific *rnaseκ-a* crispants

Melanocyte-specific and neural crest-specific knockout of *rnaseκ-a* was achieved using a modified MiniCoopR CRISPR-Cas9 system adapted from (*101*). The original 2×U6:gRNA, mitfa:Cas9 construct was genetically modified by replacing the *mitfa* promoter driving Cas9 expression with the *crestin* minimal promoter (*102*), thereby restricting Cas9 expression only in NCCs. In addition, the *mitfa* coding sequence (cDNA) present in the original construct was replaced with GFP cDNA, enabling visualization and fluorescence-based isolation of melanocytes (*54*) or NCCs.

Multiple single-guide RNAs (sgRNAs) targeting the exonic region of *rnaseκ-a* were designed using the CRISPRscan online tool based on standard guide design parameters, including the presence of an appropriate protospacer adjacent motif (PAM) sequence. A non-targeting (NT) sgRNA was used as a negative control. Complementary oligonucleotides encoding the sgRNAs were synthesized with BseRI**-**compatible overhangs, annealed, and ligated into the modified MiniCoopR vector following BseRI restriction digestion.

The recombinant plasmids were microinjected into one-cell stage zebrafish embryos, which were subsequently maintained at 27°C until the required developmental stages for fluorescence-activated cell sorting (FACS), and downstream single-cell RNA sequencing (Supplementary Methods).

### Single-cell RNA-sequencing data processing and analysis

Gene expression count matrices were processed in R using Seurat (v5.1) ((*103*). Low-quality cells and potential doublets were removed based on standard quality control metrics. The dataset with the higher cell count was randomly downsampled to achieve comparable cell numbers across datasets prior to integration.

Datasets were normalized using LogNormalize, and highly variable genes were identified using the variance-stabilizing transformation (VST) method. WT and KO datasets were integrated using Seurat’s anchor-based workflow, followed by scaling and principal component analysis (PCA). The first 20 principal components were used for neighbourhood graph construction and clustering (resolution = 0.4). Clusters were visualized using uniform manifold approximation and projection (UMAP). Differential gene expression was assessed using the Wilcoxon rank-sum test implemented in FindMarkers, with Bonferroni-adjusted p-values < 0.05 considered significant. Cell identities were assigned based on established neural crest and pigment lineage markers. Gene Ontology (GO) enrichment and gene set enrichment analysis (GSEA) were performed to identify biological processes and pathways associated with RNase κ perturbation. Developmental trajectories in the human dataset were inferred using Monocle 3. The integrated Seurat object was converted into a cell_data_set object, followed by dimensionality reduction, principal graph learning and pseudotime ordering to assess progression from pluripotent cells through neural crest intermediates toward the melanoblast lineage.

EMT scores were calculated using Seurat’s AddModuleScore function with epithelial and mesenchymal gene signatures obtained from the EMTome database (Vasaikar et al., 2021; http://ec2-3-231-76-84.compute-1.amazonaws.com/emtome/querySignature.html). Epithelial (E) and mesenchymal (M) scores were calculated for each annotated cluster, and the E/M ratio was visualized using violin plots. Differences in E and M scores between WT and KO cells within each cluster were represented using dumbbell plots.

### Immunofluorescence staining and quantitative image analysis

Immunofluorescence staining was performed at different stages of differentiation to assess protein expression and subcellular localization. hiPSCs were seeded onto Matrigel-coated glass coverslips and subjected to directed differentiation. At the indicated stages, cells were fixed with 4% paraformaldehyde (PFA) for 15 min at 37°C. All subsequent steps were performed at room temperature unless otherwise specified.

Fixed cells were washed with 1× PBS and permeabilized with 0.1% Triton X-100 for 10 min (cytoplasmic proteins) or 15 min (nuclear proteins). Following three washes with PBST (1× PBS containing 0.01% Tween-20), cells were blocked with 5% normal goat serum (NGS) for 1 h and incubated with primary antibodies against CDH1 (Abcam; Cat. No. ab1416), VIM (Cell Signaling Technology; Cat. No. 5741) and MITF (Abcam; Cat. No. ab12039) for 2 h. After three PBST washes, cells were incubated with appropriate fluorophore-conjugated secondary antibodies for 1 h, followed by DAPI counterstaining for 15 min. Coverslips were mounted using QuenchShield™ Mountant (G-Biosciences; Cat. No. 786-1269). Images were acquired using a Leica SP8 laser-scanning confocal microscope. Fluorescence intensity and protein localization/co-localization were analysed using ImageJ.

### FACS-based quantification of cell populations

Flow cytometry was used to quantify the frequency of MITF-, CDH1- and VIM-positive cell populations in melanoblasts and neural crest cells (NCCs). Cells were collected at the indicated stages of differentiation and processed according to the protein’s subcellular localization. For intracellular proteins (MITF and VIM), cells were fixed and permeabilized before antibody staining. For cell-surface CDH1 staining, cells were directly blocked with 5% BSA for 1 h. Following blocking, cells were washed with wash buffer (5% FBS in 1× PBS) and incubated with the respective primary antibodies diluted in 1% BSA for 30 min. After washing, cells were incubated with fluorophore-conjugated secondary antibodies for 30 min. Cells were subsequently washed, resuspended in wash buffer and analysed by flow cytometry. Unstained cells and appropriate IgG isotype controls were included to establish background fluorescence and define positive populations.

Flow cytometry data were analysed using FlowJo (v10.10.0), and the percentage of positive cells was quantified and represented as bar plots. Experiments were performed using two biological replicates, and statistical comparisons between WT and KO conditions were performed using GraphPad Prism (v9).

### Transwell migration assay

Transwell migration assays were performed using Corning® BioCoat® Matrigel® Invasion Chambers with 8.0-µm polyethylene terephthalate (PET) membranes (Corning; Cat. No. 354480) following the protocol from (*105*). hiPSCs were differentiated according to the standard neural crest differentiation protocol until Day 11, with the omission of BMP4 and EDN3. The resulting NCCs were dissociated and seeded as droplets onto plates coated with poly-L-ornithine, laminin, and fibronectin in N2 differentiation medium supplemented with 20 ng/mL fibroblast growth factor 2 (FGF-2). The cells were expanded until Day 14.

At Day 14, the NCCs were dissociated and seeded into the upper chambers of the Transwell inserts at a density of 50,000 cells per insert. DMEM/F-12 medium supplemented with 10% FBS was added to the lower chambers to provide a chemoattractant. The cells were allowed to migrate for 6 h at 37°C in a humidified incubator with 5% CO₂.

Following incubation, the medium was aspirated from the inserts, and non-migrated cells remaining on the upper surface of the membrane were removed using cotton swabs. The inserts were then transferred to fresh wells containing a clean reservoir and washed with 1× PBS. Cells that had migrated to the underside of the membrane were fixed with 4% PFA for 15 min at 37°C and subsequently stained with Crystal Violet for 15 min. The inserts were then rinsed with 1× PBS followed by deionized water and allowed to air-dry. Images were acquired using an Olympus SZX16 microscope. The number of migrated cells per field was quantified using ImageJ, and the migration efficiency was compared between the experimental conditions.

### Small-RNA sequencing analysis

Single-end 50-bp sequencing reads from small-RNA libraries were processed using Cutadapt (*106*) to remove the 3′ adapter introduced during QIAseq miRNA library preparation and residual Illumina adapter sequences. Reads shorter than 18 nt or longer than 40 nt after trimming were discarded. The filtered reads were aligned to the human reference genome (GRCh38) using Bowtie (*107*), allowing up to two mismatches per alignment (-v 2) and reporting up to 100 alignments per read (-k 100) to accommodate multi-mapping reads originating from repetitive genomic regions. The resulting SAM files were converted to BAM format, coordinate-sorted, and indexed using SAMtools.

To exclude reads derived from annotated non-target RNA species, alignments overlapping rRNA, tRNA, miRNA, snoRNA, snRNA, structural RNA, and other annotated RNA features were sequentially filtered using BEDTools (*108*). Alignments to non-canonical contigs were excluded, retaining reads mapped to chromosomes 1–22, X, Y, and the mitochondrial chromosome. Read-length distributions were calculated for WT and RNase κ knockout (KO) samples and normalized to reads per million genome-mapped reads (RPM). Sequence logos representing RNase κ-dependent small RNAs, KO-emergent small RNAs, and shared small RNAs were generated using WebLogo (*109*).

The genomic distribution of reproducibly detected small-RNA alignments measuring 23–34 nt across biological replicates was assessed using RepeatMasker and genic feature annotations. Alignments overlapping RepeatMasker-annotated repetitive regions were classified as repeat-associated. The remaining alignments were sequentially assessed for overlap with annotated exonic, promoter, and intronic regions using strand-specific BEDTools intersections.

### TE-nearby gene expression analysis

To investigate the potential association between differentially expressed transposable elements (TEs) and the expression of nearby genes, individual TE loci and their genomic coordinates were obtained using TElocal (*91*). TE expression was quantified at the level of individual genomic TE loci, and differential expression between wild-type and RNase κ knockout samples was assessed using DESeq2 across the iPSC, NCC and melanoblast stages. TE loci showing increased expression in the RNase κ knockout condition were selected for downstream proximity analysis based on a positive log₂ fold change (log₂FC > 0) and a nominal p-value < 0.05. Upregulated TEs were prioritised based on the hypothesis that impaired piRNA-mediated TE regulation following RNase κ loss may result in increased TE expression.

To identify genes located in proximity to the selected upregulated TE loci, genomic windows extending ±1 kb, ±5 kb, ±10 kb and ±25 kb from the TE coordinates were generated. These TE-proximal genomic intervals were intersected with gene annotations to identify genes located within each predefined distance range. The log₂ fold-change values of the corresponding genes obtained from the stage-matched wild-type versus RNase κ knockout differential gene expression analyses were then assessed. The distribution of gene expression changes associated with genes located within each TE-proximity window was visualised using violin plots.

### Comparative analysis of EMT-associated transposable element families across species

To compare TE families associated with EMT across different biological contexts with those altered following RNase κ loss, we examined published datasets encompassing TGF-β-induced EMT in human MCF10A and mouse NMuMG cell lines, as well as studies investigating TE involvement in neural crest migration in zebrafish and chick (*45*, *89*, *90*). For the human and mouse datasets, TE families reported to be significantly enriched within 5 kb of EMT-associated genes were retrieved. Additionally, TE families functionally implicated in developmental EMT-associated processes in zebrafish (BHIKHARI-1 and BHIKHARI-2) and chick (ENS-1/ENS-3) were included.

For the RNase κ knockout dataset, differentially expressed TE loci at day 11 of hiPSC-to-melanocyte differentiation were classified as upregulated or downregulated based on log2 fold change and adjusted *p*-value (adjusted *p* < 0.05). TE loci were identified using RepeatMasker annotations, and their corresponding subfamilies, families and classes were assigned using the human GRCh38 RepeatMasker GTF annotation. Unique TE families represented among significantly upregulated loci were extracted for comparison.TE families across the five datasets (human MCF10A, mouse NMuMG, zebrafish, chick and RNase κ KO) were compiled, and their presence or absence was visualized using dot plots generated with ggplot2 in R. TE families were grouped by class (LTR, LINE, SINE, DNA and Satellite) to illustrate their distribution across the datasets.

### Statistical analysis

Statistical analyses were performed using GraphPad Prism (v9). Comparisons between two experimental groups were performed using a two-tailed unpaired Student’s *t*-test (with Welch correction in appropriate experiments), whereas comparisons involving more than two groups were analysed using one-way analysis of variance (ANOVA) followed by the appropriate post hoc multiple-comparisons test, where applicable. Data are presented as mean ± standard deviation (SD) unless otherwise stated. Statistical significance was defined as *p* < 0.05. In all figures, significance is denoted as follows: *p* < 0.05 (*), *p <* 0.01 (**)*, p <* 0.001 (***), and *p* < 0.0001 (****).

## Disclosure for use of AI

The authors acknowledge the use of GPT (Versions 5 and 6; OpenAI) to assist in writing R scripts and Bash scripts for sequencing data analysis. All generated code was reviewed by the corresponding author and validated against established methods reported in published studies. The methodologies implemented in these scripts are described in detail in the Materials and Methods section, under the respective sequencing analysis subsections. The authors take full responsibility for the accuracy and integrity of the analyses and the content of the published manuscript.

## Acknowledgements

The authors acknowledge the use of GPT-6 (OpenAI) to assist in language refinement and drafting of the manuscript text. The generated content was subsequently reviewed, edited, and revised by the authors, who take full responsibility for the final manuscript.

## Author contributions

JR designed and performed the experiments and contributed to data analysis, validation, and manuscript writing. AN performed the zebrafish single-cell experiments, while BS and DA conducted the other zebrafish experiments. VS generated the iPSC knockout lines under the supervision of SR. KA and AA contributed to data analysis. SD contributed to data interpretation and experimental design, while RP performed single-cell RNA sequencing. VTN contributed to conceptualization, funding acquisition, project management, data review, and manuscript writing.

## Data availability

The sequencing data generated in this study have been deposited in the Gene Expression Omnibus (GEO) database and are available under the following accession numbers: bulk RNA-sequencing data (GSE353223), small RNA-sequencing data (GSE353224), hiPSC-to-melanoblast differentiation single-cell RNA-sequencing data (GSE353251), and zebrafish single-cell RNA-sequencing data (GSE353235).

## Supplementary Methods

Contains additional information on methods and details pertaining to analysis are elaborated

## List of Supplementary Tables

Supplementary Table S1. Raw sequencing read counts and differential gene expression analysis comparing wild-type (WT) and RNase κ -knockout (KO) hiPSCs, neural crest cells (NCCs), and melanoblasts.

Supplementary Table S2. GSE Analysis and GO enrichment analysis.

Supplementary Table S3. Cell-type annotation of marker genes identified in the single-cell RNA-sequencing dataset during hiPSC-to-melanoblast differentiation.

Supplementary Table S4. Pseudotime-associated information derived from trajectory analysis of hiPSC-to-melanoblast differentiation.

Supplementary Table S5. Cell-type annotation of marker genes identified in the single-cell RNA-sequencing dataset of sorted zebrafish crestin-positive (crestin⁺) cells.

Supplementary Table S6. Small RNA sequences identified in WT and RNase κ-knockout (KO) cells, with corresponding repeat-element and gene-mapping annotations.

Supplementary Table S7. Oligonucleotide sequences used for knockout generation, mutant confirmation, and qPCR.

---

**Supplementary Figure 1.**
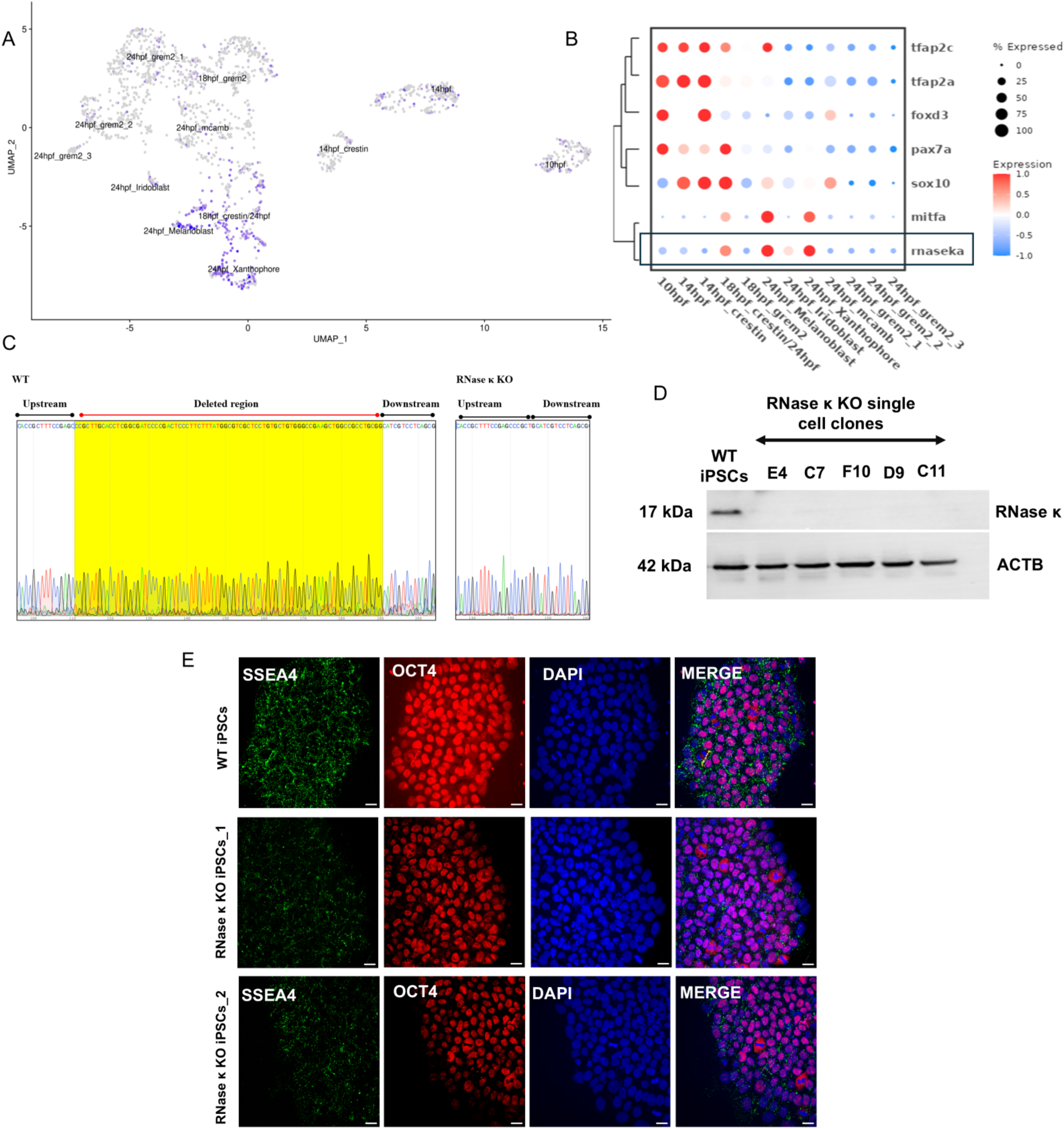
(A) Feature plot showing the expression of *rnasek-a* across developing zebrafish embryos between 10 and 24 hpf, based on reanalysis of publicly available single-cell RNA-sequencing data from Wagner et al. (2018), focusing on the crestin⁺ cell population. (B) Dot plot showing the expression of canonical neural crest markers (*tfap2a, tfap2c, foxd3, pax7a,* and *sox10*), the melanocyte lineage determinant *mitfa*, and *rnasek-a* across the annotated neural crest and neural crest-derived cell populations. (C) Representative Sanger sequencing chromatograms showing the genomic region encompassing the targeted *RNase κ* locus in wild-type and RNase κ knockout single-cell clonal hiPSCs. The deleted region in the knockout clone is highlighted in yellow. (D) Western blot analysis confirming RNase κ protein expression in wild-type and RNase κ knockout single-cell clonal hiPSCs. β-Actin (ACTB) was used as a loading control. (E) Representative immunocytochemical staining for the pluripotency markers OCT4 and SSEA4 in wild-type and two independent single-cell clonal RNase κ knockout hiPSC lines. Nuclei were counterstained with DAPI.

**Supplementary Figure 2.**
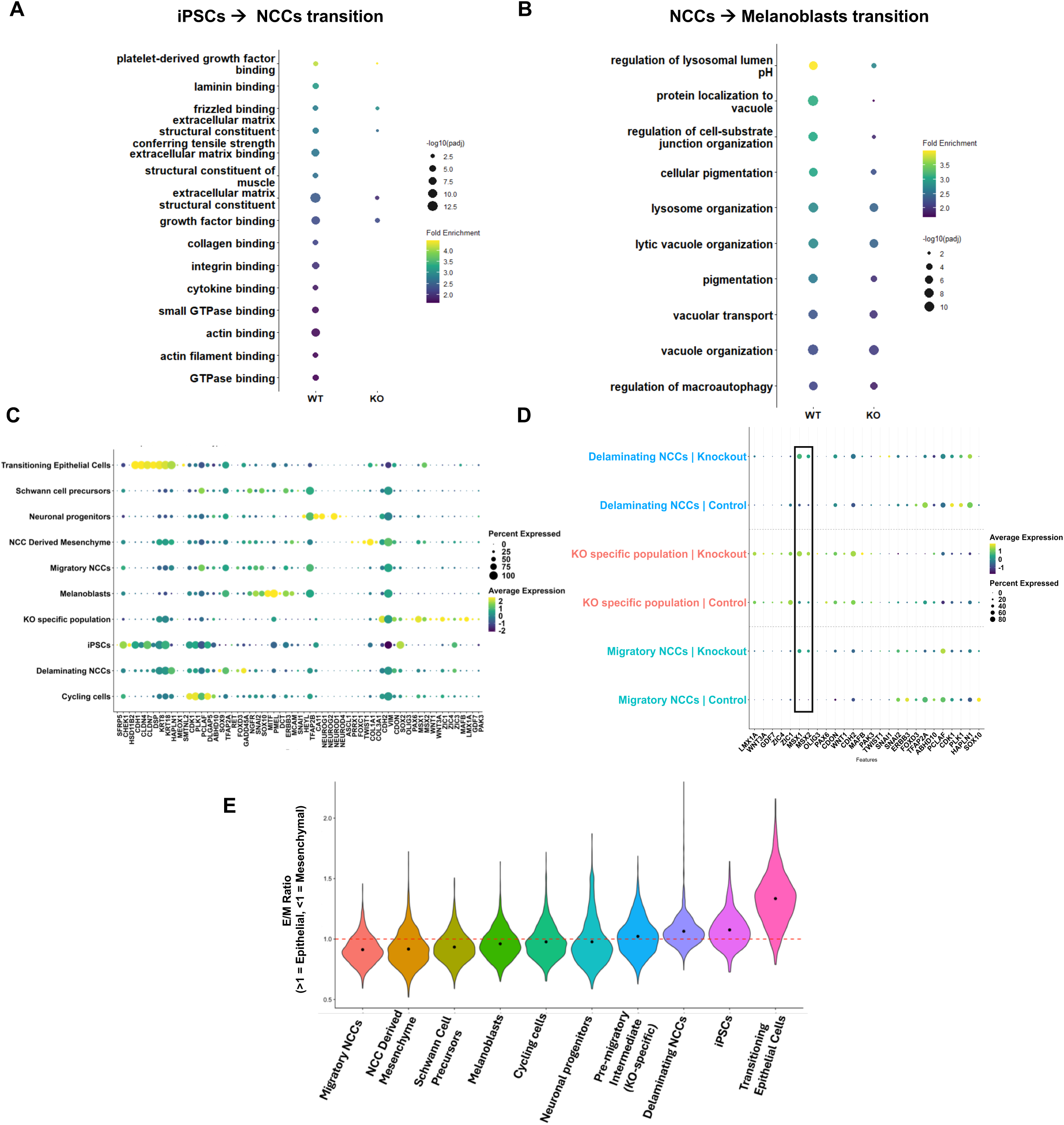
(A-B) Dot plot showing molecular functions enriched during the transition from **(A)** iPSCs to neural crest cells (NCCs) and **(B)** NCCs to melanoblasts in wild-type and RNase κ knockout conditions. Dot size represents the significance of enrichment as −log₁₀(adjusted *p* value). (C) Dot plot showing the expression of marker genes used to define the identities of the annotated cell clusters based on Soldatove et al., 2019. (D) Dot plot comparing the expression of neural plate border, pre-migratory neural crest, and early neural crest specification markers across corresponding cell clusters in wild-type and RNase κ knockout conditions. (E) Violin plots showing the distribution of epithelial-to-mesenchymal (E/M) scores across the annotated cell clusters identified by single-cell RNA sequencing.

**Supplementary Figure 3.**
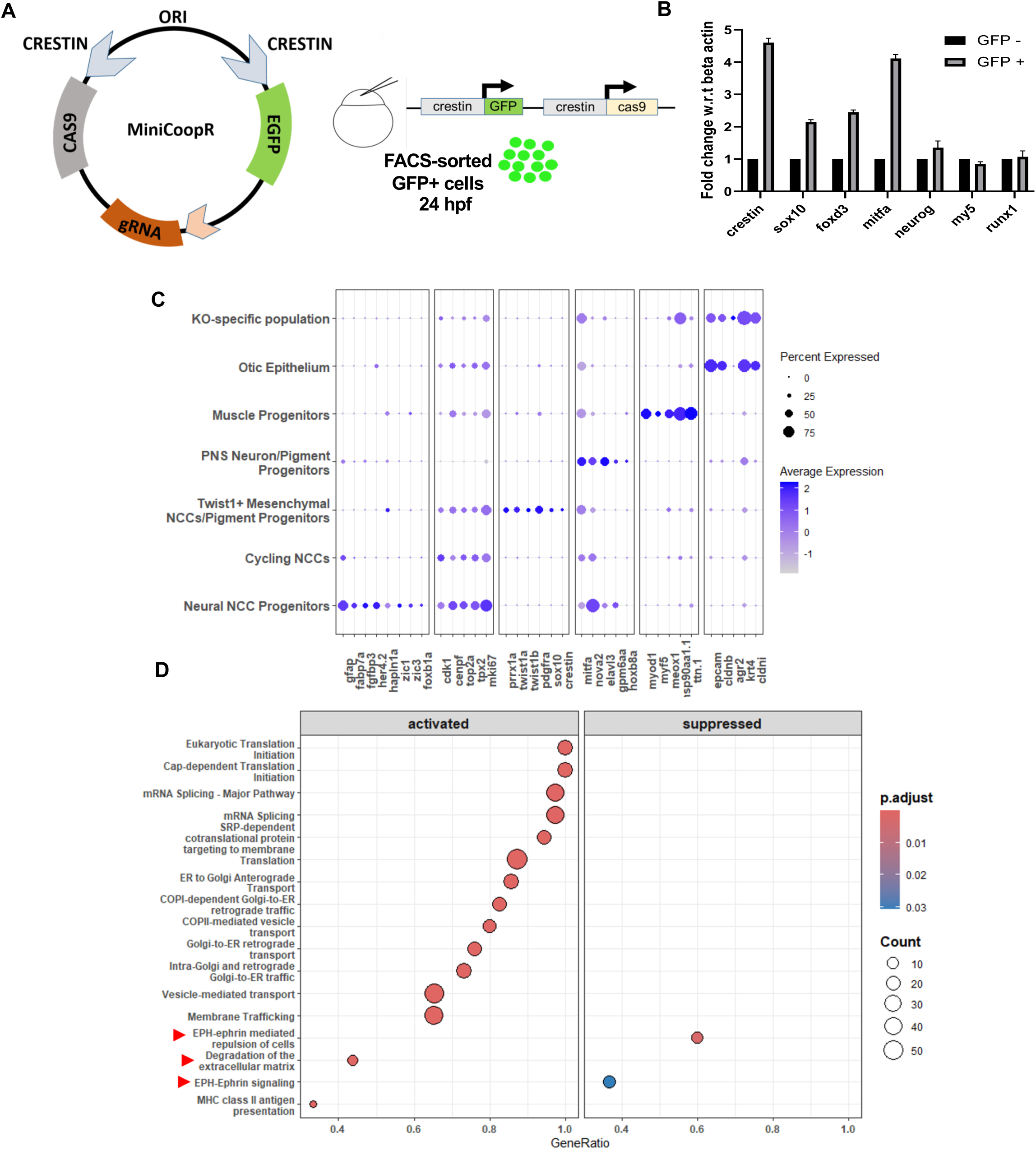
(A) Schematic representation of the transgenic construct used for neural crest-specific gene ablation, followed by embryo injection and flow cytometric sorting to isolate GFP-positive cells. (B) qPCR analysis showing the relative enrichment of neural crest-associated marker genes (*crestin, sox10, foxd3*, and *mitfa*) in GFP-positive (GFP⁺) cells compared with GFP-negative (GFP⁻) cells. Expression of *neurog, myf5,* and *runx1* was assessed as a negative control to evaluate the specificity of neural crest cell enrichment. Data are presented as mean ± SD of three technical replicates from a biological replicate. (C) Dot plot showing the expression of representative marker genes used to identify and annotate the cell populations in the single-cell RNA-sequencing dataset corresponding to Fig 3B. Dot size indicates the percentage of cells expressing each marker, while colour intensity represents the average expression level. (D) Dot plot showing biological processes enriched or depleted in the RNase κ knockout-enriched population relative to the other neural crest-derived populations, based on genes differentially expressed in the knockout-enriched population.

**Supplementary Figure 4.**
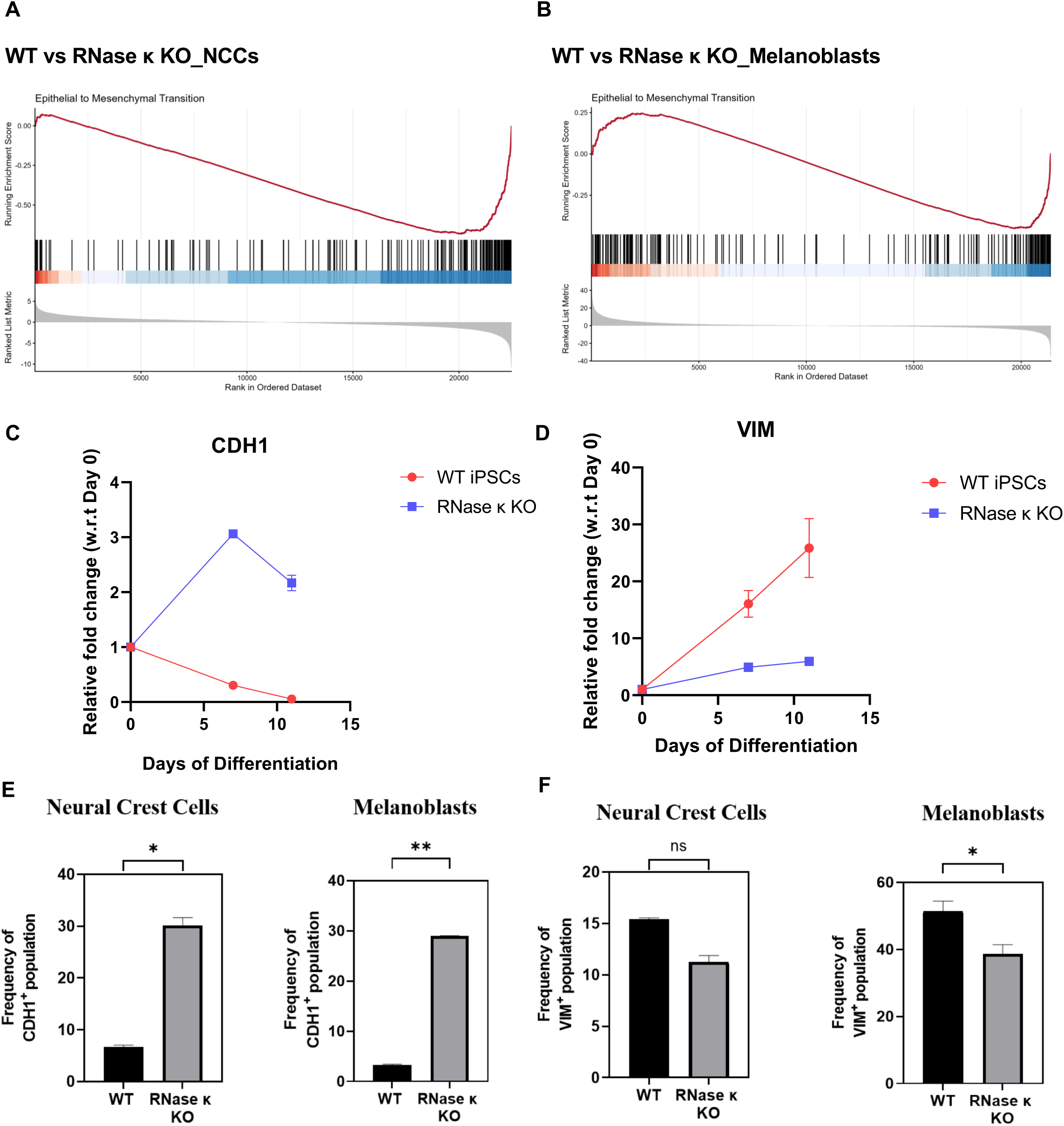
(A–B) Gene set enrichment analysis (GSEA) plots showing enrichment of the epithelial-to-mesenchymal transition (EMT) gene set in RNase κ knockout (KO) cells relative to wild-type (WT) cells in (A) neural crest cells (NCCs) and (B) melanoblasts. (C–D) Relative CDH1 (C) and VIM (D) transcript expression during iPSC-to-melanocyte differentiation in WT and RNase κ KO cells. Expression levels are presented as fold changes relative to the corresponding WT samples at each differentiation stage, which were normalized to 1. Data represent the mean ± SD of two technical replicates, corresponding to 1:5 and 1:10 dilutions of 50 ng/µL cDNA, from a single biological replicate. (E–F) Flow cytometric quantification of the percentage of (E) CDH1-positive and (F) VIM-positive cells in WT and RNase κ KO NCCs and melanoblasts. Data are presented as mean ± SD from two biological replicates. Statistical significance was assessed using an unpaired Student’s *t*-test. \**p* < 0.05 & ** *p* < 0.01

**Supplementary Figure 5.**
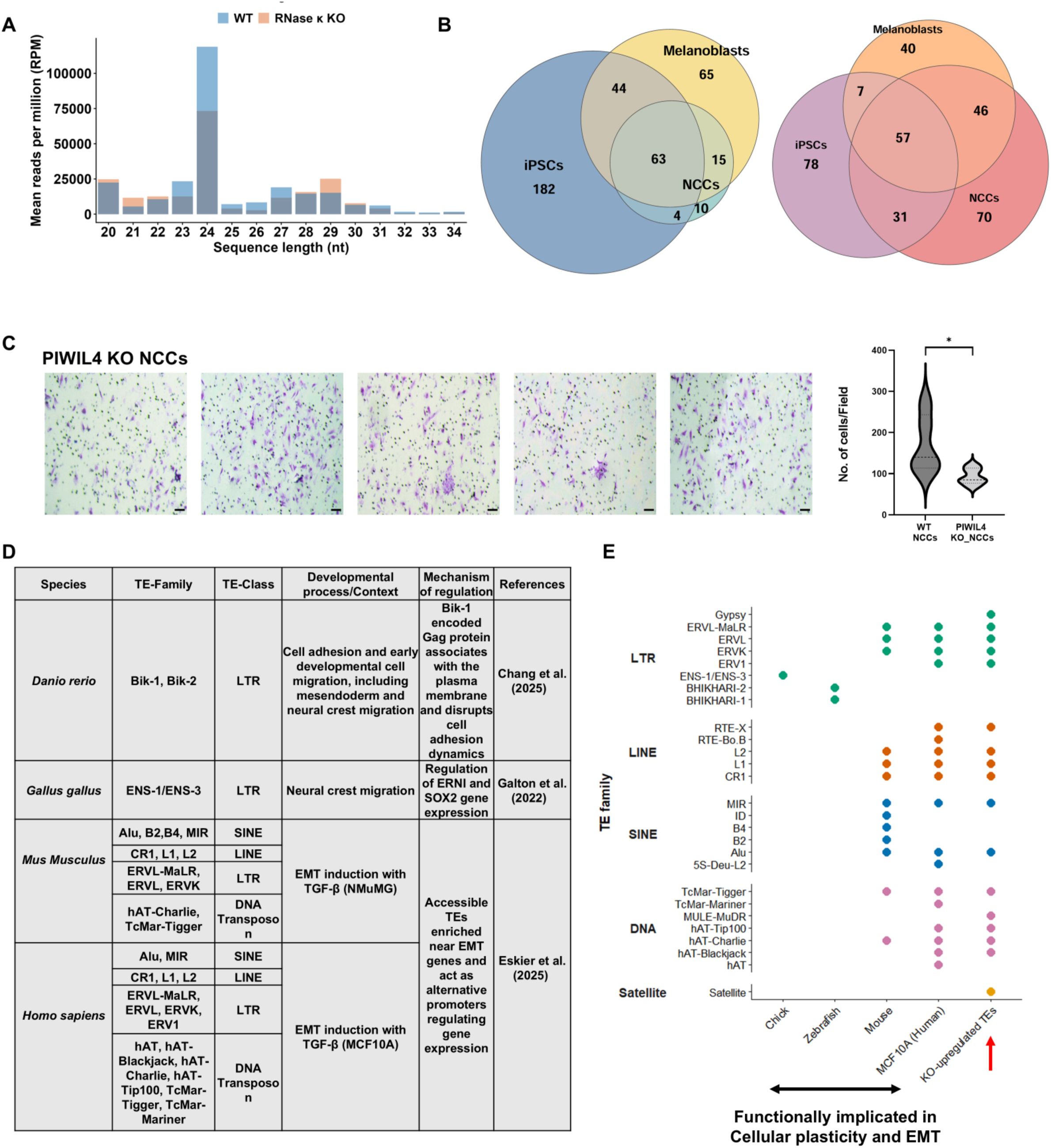
(A) Length distribution of small RNA reads in wild-type (WT) and RNase κ knockout (KO) conditions, represented as mean reads per million (RPM) for each read length (B) Euler diagrams showing the overlap of small RNA sequences detected at different stages of differentiation—iPSCs, neural crest cells (NCCs), and melanoblasts—in WT and RNase κ KO conditions, highlighting stage-specific and shared small RNA repertoires. (C) Representative crystal violet-stained images of migrated neural crest cells (NCCs) in PIWIL4 KO condition and violin plots quantifying the number of migrated cells per field in WT and PIWIL4 KO conditions. The corresponding quantification and reference images of WT can be referred from Fig 4C & 4D. Each data point represents the cell count from one of five fields analysed in a single biological replicate. Statistical significance was assessed using an unpaired Student’s *t*-test. The experiment was repeated twice to assess consistency across biological replicates. Scale bar: 20 μm. (D) Literature-curated table summarising transposable element (TE) families implicated in cell migration during early development and in transforming growth factor-β (TGF-β)-induced epithelial-to-mesenchymal transition (EMT) across different species. (E) Dot plot comparing TE families reported to have functional roles in EMT regulation with TE families dysregulated following RNase κ loss, highlighting the overlap between literature-supported EMT-associated TEs and those altered in the KO condition.

## Supplementary Methods

### Genomic DNA isolation, Gap-PCR and Sanger Sequencing for mutant confirmation

Genomic DNA (gDNA) was isolated from cultured hiPSCs using the QIAamp® DNA Mini Kit (Qiagen; Cat. No. 51304) according to the manufacturer’s instructions. Briefly, cell pellets were lysed in Buffer AL supplemented with Proteinase K, followed by incubation at 70°C for 10 min to ensure complete cell lysis. Ethanol was subsequently added to facilitate DNA binding, and the lysate was loaded onto QIAamp Mini spin columns. The columns were sequentially washed using Buffer AW1 and Buffer AW2 to remove contaminants, after which genomic DNA was eluted in nuclease-free water. The concentration and purity of the isolated DNA were determined using a NanoDrop spectrophotometer.

Genomic DNA isolated from individual hiPSC clones was used as the template for Gap-PCR to screen for CRISPR-Cas9-mediated deletions at the RNase κ locus. Primers flanking the sgRNA target sites were designed to amplify the genomic region spanning the expected deletion. PCR amplification was performed under standard cycling conditions to generate an amplicon of approximately 500 bp. The amplified products were resolved by agarose gel electrophoresis to assess the expected amplicon size, following which the PCR products were purified using FavorPrep™ Gel/PCR Purification Mini Kit and submitted for Sanger sequencing to validate the presence and sequence of CRISPR-induced mutations

### Bulk RNA sequencing analysis

Sequencing reads were adapter-trimmed and quality-filtered using fastp, with reads shorter than 30 bp discarded. Processed reads were aligned to the human reference genome (GRCh38) using HISAT2 (*1*), and the resulting alignments were converted to coordinate-sorted and indexed BAM files using SAMtools (*2*).

Gene and transposable element (TE) expression were quantified simultaneously using TEtranscripts (Jin et al., 2015), with the multi-mapping mode enabled to account for reads mapping to repetitive genomic regions. Analysis was performed using coordinate-sorted alignments and the reverse-stranded library configuration. Differential expression between KO and WT samples was assessed separately at each developmental stage using the integrated DESeq2 framework. Gene and TE annotations were supplied as GTF files, and the resulting fold changes and adjusted *p* - values were used for downstream analyses.

Functional enrichment was assessed using Gene Ontology (GO) over-representation analysis (ORA) and gene set enrichment analysis (GSEA) (*3*). For GO analysis, upregulated and downregulated genes were defined using an absolute log₂ fold change > 0.5 and an FDR-adjusted *p* - value < 0.05 and analysed separately using the enrichGO (*4*) function for Biological Process and Molecular Function categories. Significantly enriched terms were defined by an adjusted *p* - value < 0.05. For GSEA, genes were ranked by their DESeq2 test statistics and analysed against curated gene-set collections, excluding gene sets containing fewer than 10 genes. Enrichment was evaluated using normalized enrichment scores (NES), with pathways meeting an FDR-adjusted *p -* value < 0.05 considered significant.

### Isolation of *crestin*:GFP^+^ cells by Fluorescent activated cell sorting (FACS)

Embryos microinjected with the modified MiniCoopR construct containing either the non-targeting (NT) sgRNA or *rnaseκ-a*-targeting sgRNA were maintained until 20 hpf. Embryos were dechorionated by incubation in 1 mg/mL Pronase (Sigma-Aldrich; Cat. No. 11459643001) for 15 min at room temperature. Following dechorionation, embryos were transferred to 1.5 mL microcentrifuge tubes and deyolked using Ringer’s solution. The embryo suspension was centrifuged at 100 × g for 5 min at 4°C, after which the supernatant was discarded.

The embryo pellet was dissociated by incubation in TrypLE Express (Gibco; Cat. No. 12563) for 15 min at room temperature with intermittent gentle pipetting to obtain a single-cell suspension. The filtered cell suspension was washed once with ice-cold phosphate-buffered saline (PBS) by centrifugation at 500 × g for 10 min at 4°C in a fixed-angle rotor centrifuge. The resulting cell pellet was resuspended in FACS buffer (PBS supplemented with 10% fetal bovine serum) and passed through a BD FACSAria II cell sorter to isolate GFP^+^ cells for downstream single-cell RNA sequencing.

## Single cell RNA sequencing

### hiPSC-derived NCCs and melanocyte lineage cells

Single-cell RNA sequencing was performed on wild-type (WT) and RNase κ KO cells collected at Day 0 (hiPSCs), Day 7 (neural crest cells, NCCs), and Day 9 (NCC-to-melanoblast transition). Cells from the three stages were pooled before library preparation at a ratio of 20:40:40, respectively. Libraries were prepared using the Illumina Single Cell 3′ RNA Prep Kit according to the manufacturer’s instructions. Library quality was assessed using the High Sensitivity D1000 ScreenTape Assay on an Agilent TapeStation System, and libraries were sequenced on an Illumina NextSeq 2000 platform. BCL files were processed using Illumina BaseSpace Sequence Hub for demultiplexing, alignment to the human reference genome (GRCh38), and generation of gene expression count matrices.

### Zebrafish Neural crest cells

FACS-isolated *crestin:*GFP^+^ cells (Refer Supplementary Methods) were processed for single-cell RNA sequencing using the 10x Genomics Chromium Next GEM Single Cell 3′ Reagent Kit v3.1, following the manufacturer’s instructions. Libraries were assessed using the High Sensitivity D1000 ScreenTape Assay on an Agilent TapeStation System and sequenced on an Illumina NextSeq 2000 platform. Raw sequencing data were processed using Cell Ranger (v6.1.2) for FASTQ generation, alignment to the *Danio rerio* reference genome (Ensembl GRCz11), and generation of gene expression count matrices.

### Quantitative Real-Time PCR (qRT-PCR)

Total RNA was isolated using the NucleoSpin TriPrep Mini kit (Macherey-Nagel) according to the manufacturer’s instructions. The concentration and purity of the isolated RNA were assessed using a NanoDrop spectrophotometer. One microgram of RNA was used for first-strand complementary DNA (cDNA) synthesis using the PrimeScript First Strand cDNA Synthesis Kit according to the manufacturer’s protocol. The resulting cDNA was diluted and used as the template for quantitative real-time PCR (qRT-PCR).

qRT-PCR was performed using a 2× SYBR Green-based master mix containing Hot-Start Taq DNA polymerase, SYBR Green I dye, deoxyribonucleoside triphosphates (dNTPs), and optimized reaction buffers with stabilizers (G-Biosciences; Cat. No. 786-1979). Gene-specific primers were designed to span exon–exon junctions, with an optimal annealing temperature of 60°C and an expected amplicon size of 80–150 bp. The reactions were performed for 35 amplification cycles under the optimized cycling conditions. The threshold cycle (Ct) values obtained were used for relative quantification of gene expression. Expression levels were initially normalized to the corresponding housekeeping gene (*ACTB*), and relative changes in transcript abundance were calculated using the comparative ΔΔCt method. Gene expression was subsequently expressed relative to the appropriate experimental control.

### Western Blot

Human iPSCs were detached using ReLeSR (STEMCELL Technologies; Cat. No. 100-0483), washed with 1× PBS and lysed in ice-cold RIPA buffer (G-Biosciences; Cat. No. 786-723) supplemented with protease inhibitor cocktail (Roche; Cat. No. 4693132001). Lysates were incubated on ice for 30 min and centrifuged at 13,000 rpm for 30 min at 4°C. The supernatants were collected, and protein concentrations were determined using the bicinchoninic acid (BCA) assay.

Equal amounts of protein were separated by SDS-PAGE using 10%, 12% or 15% gels, depending on the target protein’s molecular weight, and transferred onto 0.2 or 0.45 μm PVDF membranes. Membranes were blocked with 5% skimmed milk for 1 h at room temperature and incubated overnight at 4°C with primary antibodies against RNase κ (MyBioSource; Cat. No. MBS9205876), MITF (Abcam; Cat. No. ab12039). Following washing, membranes were incubated with HRP-conjugated secondary antibodies for 2 h at room temperature. Protein bands were detected using an enhanced chemiluminescence (ECL) substrate and imaged using a chemiluminescence detection system. β-Actin (ACTB; Abclonal; Cat. No. AC028) was used as the loading control. Band intensities were quantified using ImageJ and normalized to β-actin.

### Small RNA sequencing sample preparation

Total RNA previously isolated from wild-type (WT) and RNase κ knockout (KO) hiPSCs, neural crest cells (NCCs), and melanoblasts was used for small-RNA profiling. Small RNAs (20–50 nt) were size-selected using a 15% polyacrylamide gel containing 8 M urea, with synthetic 20- and 50-nt oligonucleotides as size markers. The excised gel region was subjected to RNA elution, phenol:chloroform:isoamyl alcohol extraction, ethanol precipitation, and resuspension in nuclease-free water. To enrich for small RNAs with 2′-O-methylated 3′ termini, size-selected RNA was treated with 25 mM sodium periodate in 0.06 M sodium tetraborate and 0.06 M boric acid buffer (pH 8.6) on ice in the dark for 30 min (*5*). A matched aliquot without sodium periodate served as the untreated control. Reactions were quenched with 15% glycerol for 15 min, followed by ethanol precipitation and RNA quality assessment using an Agilent TapeStation. Small-RNA libraries were prepared using the QIAseq miRNA Library Kit according to the manufacturer’s instructions and sequenced on an Illumina NextSeq platform to generate single-end reads.

